# Colonization, assortative mating, elite over-reproduction, discrimination and non-causal genotype associations with social traits

**DOI:** 10.64898/2026.12.22.776268

**Authors:** Rasmus Nielsen

## Abstract

Statistical associations between genotype and social outcomes such as wealth, education, and occupational status are often reported in studies of human heritability. We analyze a population-genetic model in which such traits are transmitted entirely socially, with no genetic effects, and ask what associations can be generated by colonization events and assortative mating. In this model, a merger of genetically differentiated groups that installs one group as an economic elite creates a correlation between the trait and every marker in the genome of magnitude up to 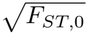, where *F*_*ST*,0_ is the initial genetic differentiation between the groups. In an infinite population, it then decays by a factor (1 + *ρ*)/2 per generation, where *ρ* is the correlation between mates in the trait. In a finite population, it settles at an equilibrium determined by the effective population size and *ρ*. Repeated colonizations, elite over-reproduction, and discrimination can increase the correlation. Even without discrimination, the apparent SNP heritability of a non-genetic trait can remain large for tens to more than 100 generations. We derive the expected squared correlation at the equilibrium, and we quantify the resulting inflation of association test statistics and heritability estimates. Most false single-marker associations disappear after standard corrections for population structure, but at the equilibrium, Haseman–Elston and REML heritability estimates remain inflated after correction. This model of colonization and assortative mating, without causal genetic effects, reproduces patterns commonly cited as evidence for genetic transmission of social status. It is also consistent with the centuries-long association between Norman surnames and elite status.

## 1. Introduction

Wealth, social status, and many other social traits tend to run in families. Conventional parent–offspring studies estimate intergenerational wealth elasticities (the expected percentage difference in a child’s wealth per 1% difference in parental wealth) of roughly 0.3–0.4 [1]. Designs that track families over longer time reveal even greater persistence. Using rare surnames linked to probate records of wealth at death, Clark and Cummins [2] estimated an underlying intergenerational persistence of wealth in England of 0.70–0.75, stable from 1858 to 2012, with significant wealth correlations between relatives separated by five generations. In Florence, families at the top of the socioeconomic distribution among taxpayers in 1427 remain overrepresented at the top today, nearly six centuries later [3], and surnames associated with the Norman conquerors of England in 1066 remained overrepresented among elites for more than eight centuries [4]. Two very different explanations for this pattern are generally proposed: (1) purely social transmission including bequests, human-capital investment, nepotism, and institutional advantage and (2) biological transmission of heritable traits that cause economic success. These explanations can be difficult to distinguish, but have very different implications for policy.

The controversy regarding the results of Clark [5] illustrates the difficulty of distinguishing these explanations. Clark [5] analyzed 422,374 English individuals spanning 1600–2022 and showed that correlations in social status between relatives decline by a nearly constant factor of ∼0.79 per step of separation in the family tree, and had remained essentially unchanged across four centuries. He further showed that the full matrix of kinship correlations conforms closely to Fisher’s [6] model of additive genetic inheritance under strong assortative mating. From this, Clark [5] concluded that, within families, social status is transmitted largely through genetics-like inheritance (see also Lee [7]). The paper was heavily criticized with the central objection being that social inheritance can generate the same observations. This argument was formally developed by Benning et al. [8], who argued that models of vertical cultural transmission with assortative mating [10, 11] generate exactly the same structure of kinship correlations, including the constant geometric decline that Fisher’s model predicts, without causal genetic contributions. Phenotypic correlations among relatives cannot, without strong modeling assumptions, distinguish between genetic and social transmission of status.

In part of the economics literature, genotype–wealth associations are interpreted causally, favoring “genetic endowments” as a partial explanation of wealth inequality. For example, Barth, Papageorge and Thom [12] showed that a polygenic score for educational attainment robustly predicts household wealth at retirement. In their study, a one standard deviation increase in the score is associated with ∼25% greater wealth. They suggested that genetic transmission of traits related to wealth may be one component of the intergenerational persistence of wealth, but cautioned against a causal interpretation. However, estimating the causal (direct) genetic contribution to social phenotypes from population samples is difficult. Uncorrected population stratification, assortative mating, and “genetic nurture” (effects of parental genotype transmitted through the environment) all inflate population-level associations, heritability estimates, and polygenic-score predictions [13, 14, 15, 16]. The field has, therefore, moved toward family-based designs that exploit random segregation of alleles among siblings, or parental-genotype controls, to isolate direct genetic effects [17, 18]. For socioeconomic phenotypes these designs consistently yield much smaller estimates than population designs. For example, [19] show that polygenic scores explain 1–5% of income variance, and parental-genotype controls indicate that only about one-quarter of this reflects direct genetic effects [19].

The small direct genetic effects estimated for most socioeconomic phenotypes in family-based designs challenge the observation of quantitative-genetics-like persistence documented by Clark [5]. The reconciliation proposed by many geneticists, before and in response to Clark’s paper, is that population-level associations are dominated by population stratification and genetic nurture, i.e., effects of the genotypes of relatives transmitted through the family environment [13], together with vertical social transmission and assortative mating [8, 20]. However, these explanations do not specify a mechanism that maintains genotype–wealth correlations across generations without direct genetic effects. Vertical transmission combined with assortative mating sustains a gene–environment correlation between the environment and the causal genetic value [21], which exists only if genotypes affect the trait. Genotype–phenotype covariance generated by a purely social process decays every generation as matings redistribute genotypes among wealth classes, and may perhaps be expected to vanish in the absence of a continuing source.

In this paper, we investigate factors that can maintain associations between genotypes and social traits without any direct causal effects. Colonization events in which genetically differentiated groups settled among, and became socially and economically dominant over, prior inhabitants have historically been common. Prominent examples include the Norman conquest of England, after which a small continental elite ruled England and Norman surnames remained overrepresented among English elites for centuries [4], the earlier settlement of Germanic groups in Britain and Italy in the fifth and sixth centuries CE [79, 131], and the even earlier Bronze Age expansion of steppe (Yamnaya) ancestry into Europe [22, 23, 24, 25]. Such events create a correlation between genetic ancestry and wealth. Subsequent within-group assortative mating, in the form of endogamy [26] or arising from status-assortative marriage markets [27, 28], together with vertical transmission of wealth, then slows its decay. We develop a population-genetic model of this process and derive the equilibrium mean squared genotype–trait association caused by genetic drift, assortative mating, and vertical inheritance of the trait. We also examine the effects of repeated colonization, elite over-reproduction and discrimination, and the consequences of these associations for GWAS and heritability estimates, including the degree to which common corrections for population structure remove false positives.

## 2 Methods and Results

### 2.1 A model of wealth and genotype after a population merger

We consider a population formed by the merger of two source groups: a group of “colonists” constituting a fraction *f* of the population, with initial wealth *w* = 1, and a resident group, constituting a fraction 1 − *f*, with initial wealth *w* = 0. Each individual carries an ancestry proportion *π* ∈ [0, 1] (the fraction of their genome deriving from colonist founders with *π* ∈ {0, 1} at the merger) and genotypes *g*_*ℓ*_ ∈ {0, 1, 2} at biallelic markers. We assume that the founder allele frequencies differ between the groups by *δ*_*ℓ*_, corresponding to an initial between-group differentiation *F*_*ST*,0_ [29] of 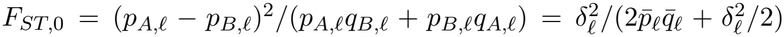, where *p*_*A,ℓ*_ and *p*_*B,ℓ*_ are the resident and colonist founder allele frequencies, 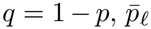_*ℓ*_ is their mean and 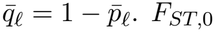, is taken equal at all loci (Appendix A).

Generations are discrete and non-overlapping, and the population size *N* is constant. Sexes are not distinguished (except in the X-chromosome analysis of Section 2.6). Each generation every individual partakes in exactly one monogamous mating pair, and mates are correlated in wealth with correlation *ρ*, the assortment parameter. Assortative mating is implemented by matching a fraction *ρ* of pairs on wealth rank and pairing the remainder at random. Pair *j* then produces *n*_*j*_ offspring, with ∑_*j*_ *n*_*j*_ = *N*. When fertility does not depend on wealth (*s* = 0 below), the *n*_*j*_ are exchangeable with mean 2 and variance *V*_*n*_, which sets the strength of genetic drift. The effective population size is 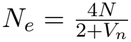 [30, 31]. Because mating is monogamous, *V*_*n*_ is also each parent’s variance in offspring number (Appendix C). A diploid Wright–Fisher population has *V*_*n*_ ≈ 2 and *N*_*e*_ = *N* and we use *V*_*n*_ = 2 (multinomial offspring numbers) as the reference case and in all simulations with *s* = 0, except the simulations with *V*_*n*_ = 4, 6 in Appendix C. However, this model differs from the classical diploid Wright–Fisher model because mating is monogamous, so siblings are full siblings.

Offspring receive the midparent wealth plus an independent, non-inherited random component (a ‘shock’ in economics), whose variance, 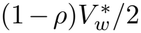 with 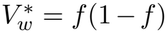 the initial wealth variance, keeps the wealth variance at 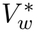 when *s* = 0 in an infinite population (Appendix A). They also, deterministically, receive the midparent ancestry. We assume Mendelian segregation of alleles at each marker. A parameter *s* ≥ 0 allows reproductive success to increase linearly with wealth by letting the expected number of offspring be proportional to a fertility weight defined as 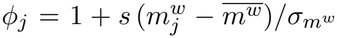, bounded below at 0.05 (Appendix A), where 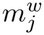is the pair’s midparent wealth and 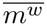 and 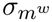 are its mean and standard deviation across pairs. For *s* = 0 the offspring number is independent of wealth. Throughout, genotypes have no causal effect on wealth, fertility, or mate choice. We phrase the model in terms of wealth for concreteness, but it applies to any phenotype transmitted as the midparent value plus an independent non-inherited component.

We derive analytical results from moment recursions (assuming an infinite population), which do not depend on *V*_*n*_, and from a stochastic recursion for finite populations, in which *V*_*n*_ enters only through *N*_*e*_. Individual-based simulations follow the model exactly (Appendices A–C). The central quantity of interest is the per-locus wealth–genotype correlation *R*_*t*_ = Corr(*w, g*_*ℓ*_)_*t*_ in generation *t*, where *w* is wealth and *g*_*ℓ*_ is the genotype at marker *ℓ*. We write *c*_*t*_ = Cov(*w, π*)_*t*_ for the wealth–ancestry covariance, *V*_*π,t*_ = Var(*π*)_*t*_ for the ancestry variance, and *c*_*ℓ,t*_ = Cov(*w, g*_*ℓ*_)_*t*_ for the covariance between wealth and marker *ℓ* (= 2*δ*_*ℓ*_*c*_*t*_ in an infinite population), where a subscript *t* on a moment denotes its value in generation *t*. For *s* = 0 the moment recursions below, with all moments expressed in units of *f* (1 − *f*), are independent of *f*.

### 2.2 Without assortative mating, the correlation decays within a few generations to a mixing–drift equilibrium

In an infinite population with *s* = 0, the wealth–ancestry covariance, and hence the covariance between wealth and every marker, obeys the exact recursion *c*_*t*+1_ = *λc*_*t*_ with

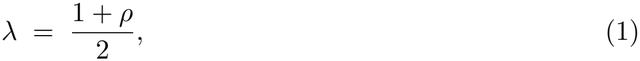

so that *R*_*t*_ = *R*_0_*λ*^*t*^ up to a factor of order 1 + *O*(*F*_*ST*,0_) (Appendix B). The factor (1 + *ρ*)*/*2 is the parent–offspring correlation of a trait transmitted as the midparent value when mates are correlated *ρ* in that trait [36, Eq. 6], the analogue of the corresponding factor for additive genetic values in Fisher’s model [6, 32]. It is also the decay factor of ancestry variance when mates’ ancestries are correlated *ρ*, ignoring segregation [33, 34], and of the genotype–phenotype correlation under cultural transmission without a direct genetic effect [35, Eq. 66]. Here it governs the covariance between ancestry and a socially transmitted trait on which mates assort. Under random mating (*ρ* = 0), *λ* = 1*/*2 and the wealth–genotype correlation halves every generation. For an initial association of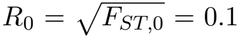 (i.e., *F*_*ST*,0_ = 0.01) *R*_*t*_ falls below 1% of its initial value within seven generations in an infinite population.

So far we have considered moments in an infinite population. In a finite population, however, the correlation does not decay to zero. Random mate assignment, Mendelian segregation, wealth shocks, and variation in offspring number introduce stochasticity that can increase the covariance in each generation. The balance between this effect and the geometric decay produces a “mixing–drift” equilibrium at every locus (Fig. 1). Because alleles are lost or fixed only on the much longer time scale of order *N*_*e*_ generations (Appendix C), we call this level an equilibrium although, strictly, all variation is eventually lost. We show (Appendix C) that, without wealth-dependent fertility (*s* = 0) and to leading order in 1*/N*, at equilibrium

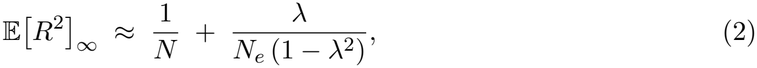

**Figure 1:**
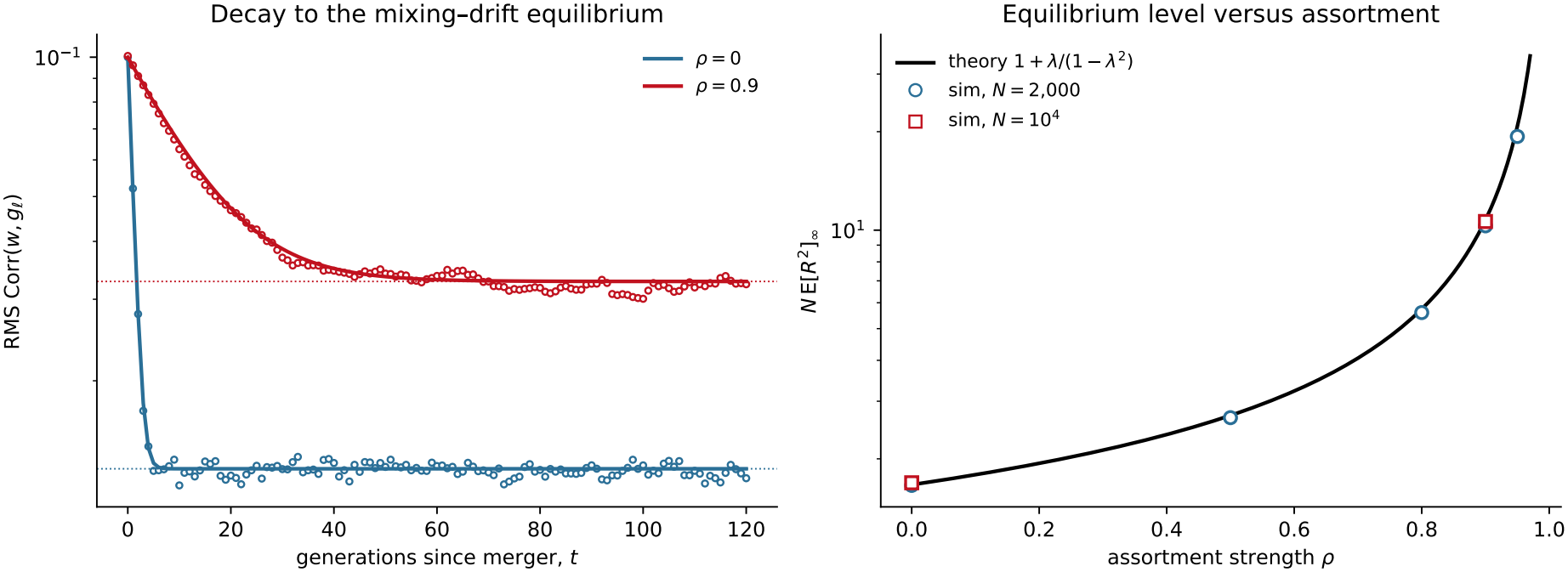
Decay of the wealth–genotype correlation to a mixing–drift equilibrium. **Left:** root-mean-square per-locus correlation after an equal merger with *F*_*ST*,0_ = 0.01, for random mating (*ρ* = 0) and strong assortment (*ρ* = 0.9), in a population of *N* = *N*_*e*_ = 10^4^ (*V*_*n*_ = 2; circles: simulation, 300 loci, two replicates; lines: 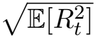; dotted: mixing–drift equilibrium, Eq. (2)). **Right:** the scaled equilibrium *N* E[*R*^2^]_*∞*_ as a function of *ρ*. The points are simulations (*V*_*n*_ = 2) at *N* = 2,000 (circles) and *N* = 10^4^ (squares) started with no founder differentiation, the line is Eq. (2) with *N*_*e*_ = *N*, 1 + *λ/*(1 − *λ*^2^). Numbers of loci, replicates and generations are given in Appendix C.

i.e., in the reference case *V*_*n*_ = 2 (*N*_*e*_ = *N*, the effective size of a diploid Wright–Fisher population), E[*R*^2^]_*∞*_ = [1 + *λ/*(1 − *λ*^2^)]*/N*. After an equal merger, the full trajectory in a finite population is 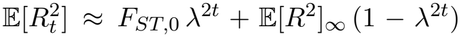. The first term of Eq. (2), 1*/N*, is the chance correlation expected among *N* unrelated individuals, which association tests already allow for. The second term represents the contribution of relatives. Full siblings share midparent wealth and half their alleles, and each further degree of cousinship multiplies the contribution by *λ*^2^ (a heuristic count over lines of descent; Appendix C). The equilibrium depends on the offspring-number variance only through *N*_*e*_. However, it also depends on the specific assumptions regarding the mating system. In fact, in a classical Wright–Fisher population, where offspring of the same parent are mostly half-siblings, the second term becomes *λ*^2^*/*(*N* (1 − *λ*^2^)) (Appendix C).

The equilibrium in Eq. (2) is the analogue, for a socially transmitted trait, of the drift-generated linkage disequilibrium between unlinked loci [40, 41]. Under random mating (*ρ* = 0), the term for relatives is 2*/*(3*N*_*e*_) in our monogamous model and 1*/*(3*N*) in its Wright–Fisher version. These equal the expected squared linkage disequilibrium between unlinked loci under monogamy [37] and under random union of gametes [41], respectively (reviewed in [31]). We have not found the general expression with assortment (*ρ >* 0) in earlier work. Eq. (2) matches simulations (*V*_*n*_ = 2) for *ρ* = 0–0.95 at *N* = 2,000 and for *ρ* = 0 and 0.9 at *N* = 10^4^ (Fig. 1, right), and the full trajectory matches simulations at *N* = 10^4^ over the first 40 generations (Fig. 1, left). At *N* = 2,000 the simulated equilibrium is 4% and 7% lower at *ρ* = 0.9 and 0.95, close to the value predicted by the finite-population correction for rank matching (Appendix C), which vanishes as *N* grows. The analytic results for the equilibrium also match the simulations well for *V*_*n*_ = 4 and 6 (Appendix C). Under random mating (*λ* = 1*/*2) the equilibrium value is small with E[*R*^2^]_*∞*_ = 1*/N* + 2*/*(3*N*_*e*_), i.e., 5*/*(3*N*) when *N*_*e*_ = *N*, an equilibrium correlation of order 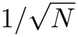. For *N* = 10^4^, the equilibrium is *R*_*∞*_ ≈ 0.013.

Consequences for association studies are examined in Section 2.8.

### 2.3 Assortative mating

Assortative mating on wealth slows the decay in the wealth–genotype correlation through the factor *λ* = (1 + *ρ*)*/*2 in Eq. (1). In an infinite population, the correlation *R*_*t*_ = *R*_0_*λ*^*t*^ has half-life *t*_1*/*2_ = ln 2*/* ln(2*/*(1 + *ρ*)): 1.0, 2.4, 6.6, 13.5, 27.4, and 138 generations for *ρ* = 0, 0.5, 0.8, 0.9, 0.95, and 0.99, respectively (Fig. 2, right). In a finite population of *N* = 10^4^ (*N*_*e*_ = *N*), after an equal merger with *F*_*ST*,0_ = 0.01, the association falls within ten generations to its mixing–drift equilibrium, 17% of its initial value, at *ρ* = 0.5, but only to 41% at *ρ* = 0.8 (Fig. 2, left). Associations that last tens of generations require strong sorting. For example, the association stays above half its initial value for 18 generations at *ρ* = 0.9 and 58 at *ρ* = 0.95. Near-complete sorting (*ρ* ≳ 0.95), as might arise from caste-like endogamy [26], slows the decay to millennial timescales in an infinite population (half-life 138 generations at *ρ* = 0.99). In a population of *N* = 10^4^, the mixing–drift equilibrium at *ρ* = 0.99 is itself as large as *R*_0_ (Fig. 2, left). Assortment also raises the relatives term of the mixing–drift equilibrium, Eq. (2), through the factor *λ/*(1 − *λ*^2^) = 2(1 + *ρ*)*/*[(3 + *ρ*)(1 − *ρ*)]. In a population of *N* = 10^4^ with *N*_*e*_ = *N* at *ρ* = 0.95 the equilibrium correlation is *R*_*∞*_ ≈ 0.046 per locus, which is almost half of the entire initial effect from a merger at *F*_*ST*,0_ = 0.01.

**Figure 2:**
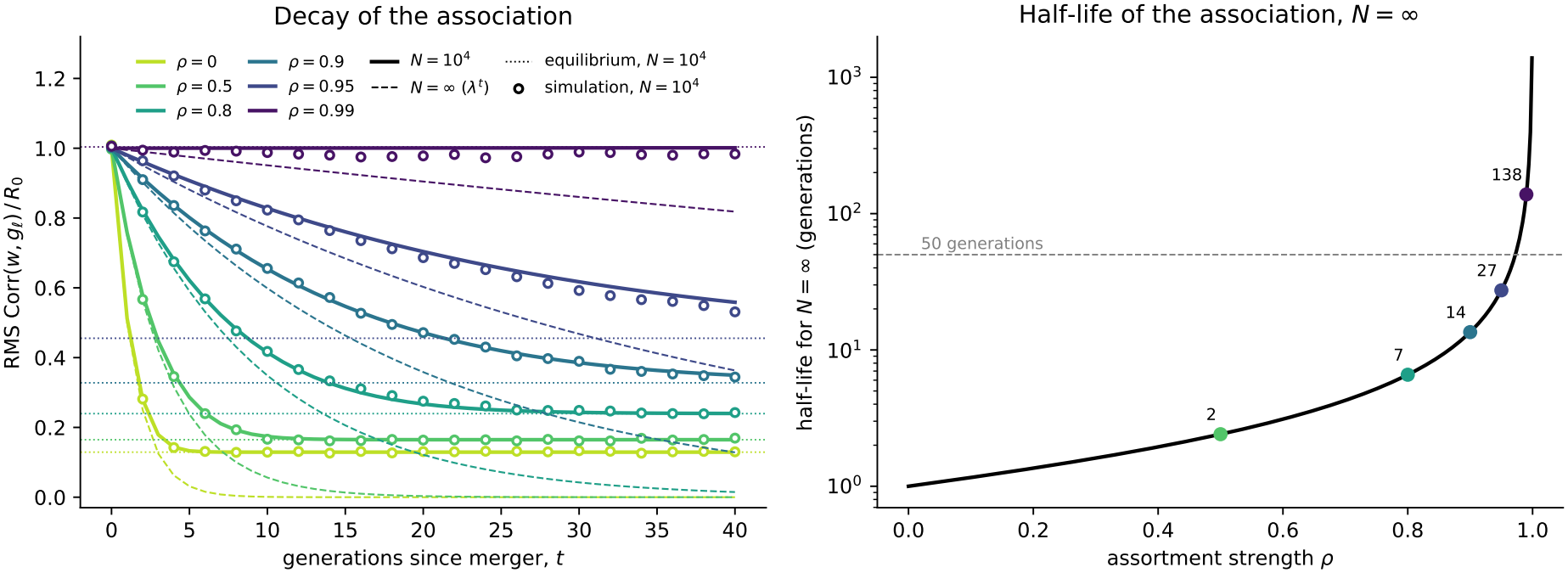
Assortative mating sets the persistence of the association. **Left:** root-mean-square per-locus wealth–genotype correlation relative to its initial value 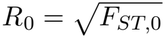, after an equal merger with *F*_*ST*,0_ = 0.01 in a population of *N* = *N*_*e*_ = 10^4^ (*V*_*n*_ = 2), for six values of the wealth correlation between mates, *ρ*. Circles: simulation (300 loci, mean of four replicates). Solid lines: theory for 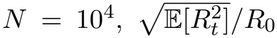 (Section 2.2). Dashed: theory for an infinite population, *λ*^*t*^. Dotted: mixing–drift equilibrium for *N* = 10^4^, Eq. (2). **Right:** half-life of the association in an infinite population, ln 2*/* ln(1*/λ*), as a function of *ρ* (log scale). Points and numbers: half-lives in generations at the values of *ρ* in the left panel. Dashed line: 50 generations.

In an infinite population, while the correlation between wealth and any individual marker decays at rate *λ*, the correlation between wealth and genome-wide ancestry has a threshold: for 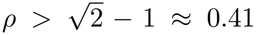, under the linear approximation of Appendix B, it converges to a nonzero limit 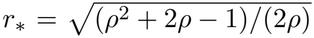. Because this approximation underestimates *V*_*π*_, *r*_*\**_ is an upper bound on the equilibrium correlation. The nonzero limit under this approximation arises because assortment on wealth induces assortment on ancestry, as assortment on one trait induces a correlation between mates in any variable correlated with it [60, 61]. Assortative mating thereby slows the decay of ancestry variance to the factor *λ*^2^ per generation at which the squared wealth–ancestry covariance decays, so their ratio stays constant. In simulations of assortment on a genetically determined trait, the correlation between trait and ancestry declines more slowly than under random mating [34], and in simulations of groups whose label is inherited from one parent, the association between group and ancestry diminishes over time although mates’ ancestries remain correlated [64].

### 2.4 Elite over-reproduction

Pre-industrial elites commonly out-reproduced the poor [46, 47], an effect that might also be true for prehistoric expansions, such as the spread of steppe ancestry into Bronze Age Europe [22, 24]. In our model, we introduce a fertility gradient *s* that acts as selection on a culturally transmitted trait, where genetic ancestry hitchhikes with it [48]. By the Price equation [50, Eq. 1] (Robertson’s secondary theorem of selection [49]), applied to ancestry, in an infinite population the mean colonist ancestry increases each generation by

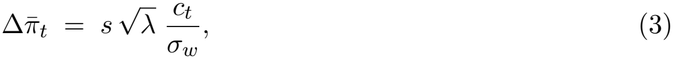

where *c*_*t*_ is the current wealth–ancestry covariance and *σ*_*w*_ the standard deviation of wealth (Appendix D). In simulations of a population of *N* = 10^4^, a colonist elite of *f* = 10% with *ρ* = 0.9 and a modest fertility gradient *s* = 0.1 ends up contributing almost all of the population’s ancestry within about a hundred generations (Fig. 3A). This is a purely demographic mechanism by which a small conquering class becomes the genetic ancestor of the population. Expansions of single male lineages have been inferred from Y-chromosome data [123, 124], and the effect has been investigated in simulation studies [52].

**Figure 3:**
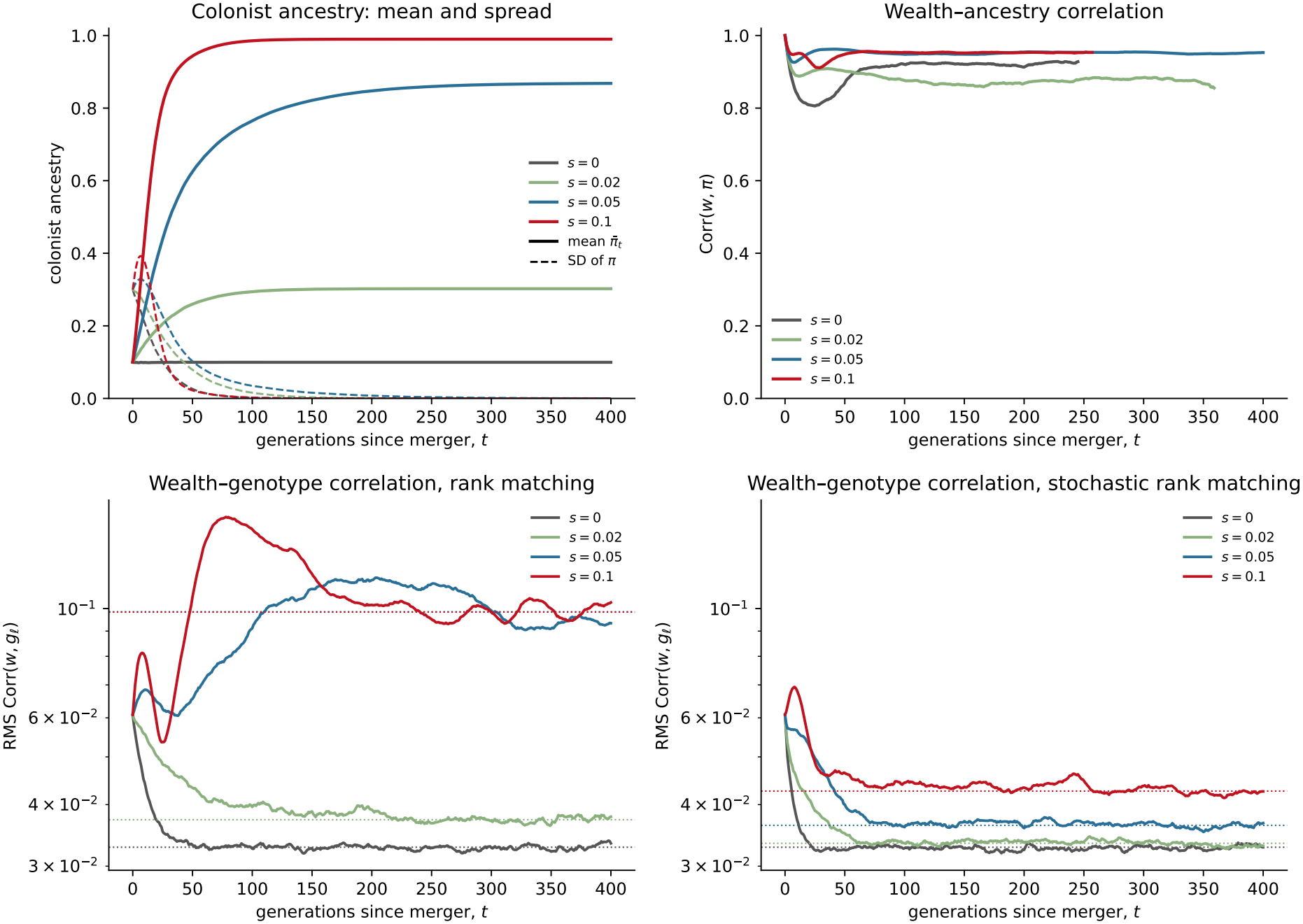
Wealth-dependent fertility spreads elite ancestry and raises the wealth–genotype correlation. A colonist elite of *f* = 0.1 merges with a resident population (*N* = 10^4^, *ρ* = 0.9, *F*_*ST*,0_ = 0.01 at *L* = 300 markers; offspring numbers multinomial with pair shares set by the fertility gradient *s*, so *V*_*n*_ = 2 at *s* = 0). Means of 20 simulations per value of *s*. **A:** mean colonist ancestry 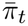 (solid) and its standard deviation (dashed). **B:** wealth–ancestry correlation. The correlation stays high because the wealth–ancestry covariance and the standard deviation of ancestry both decay to zero at the same rate (A). Curves end when the standard deviation of ancestry is below 10^*−*6^ in half of the runs. **C:** RMS per-locus wealth–genotype correlation. Dotted lines: mixing–drift equilibrium, Eq. (2) (*s* = 0), and mean over generations 250–400 (*s >* 0). A–C use the rank matching of the model. **D:** as C, under stochastic rank matching with the same *ρ* (Appendix D). Its mate correlation is lower in the first few generations, while wealth is still nearly two-valued (correlation of mates’ wealth at *s* = 0: 0.64 at the merger and 0.81 one generation later, against 0.89–0.91 under rank matching; means over 5 further simulations).

Selection on wealth affects the wealth–genotype association in two ways. First, it changes the founder association transiently. In simulations, the per-locus association first rises above its initial value, by up to a third at *s* = 0.1, as the spread of elite ancestry increases the ancestry variance (Fig. 3A–C). As elite ancestry approaches fixation, the ancestry variance, and with it the founder association, disappears. In a finite population, fertility differentials have a second, larger and lasting effect through drift: because offspring number is now correlated with a heritable variable, its effects accumulate over generations and reduce *N*_*e*_ below its value at *s* = 0 [53, 54, 55, 56, 57, 58], which, by Eq. (2), increases the mixing–drift equilibrium. In the simulations of Fig. 3 (*ρ* = 0.9), *N* E[*R*^2^] averaged over generations 250–400 rises from 10.7 at *s* = 0 to 13.9 and 97 at *s* = 0.02 and 0.1, while *N*_*e*_ falls to about 7,600 and 95. Under rank matching at *s* ≥ 0.05 the association converges only over hundreds of generations (Table 3), and Eq. (2) evaluated at these *N*_*e*_ overstates it (Appendix D). We propose that this is because the association reflects recent relatedness, whereas *N*_*e*_ reflects coalescence over many generations.

Under rank matching a wealthy individual’s midparent wealth equals its own with probability *ρ*, so wealthy lineages regress little toward the mean. At *ρ* = 0.95 and *s* = 0.05–0.1, the 10 ancestors 100 generations back with the largest genetic contributions were about three standard deviations above mean wealth and supplied 20–36% of the genome (Table 3). The size of the effect therefore depends on how closely the wealthiest are matched. Under stochastic rank matching (Appendix D), partners of the very wealthiest are less often equally wealthy.

### 2.5 Repeated colonizations

The association from a single colonization event eventually decays, but historical populations may experience repeated mergers of population groups. The effect of recurrent mergers on admixture proportions and allele frequencies has been previously studied (e.g., [73, 74, 76]). Here we are interested in the effect on associations between genotypes and social traits. When colonization events recur every *T* generations, the per-locus association follows a sawtooth pattern. Each invasion resets the per-locus correlation carried by the new invaders’ ancestry to a value *R*_0_, which then, as previously, decays by a factor of about *λ* per generation toward the mixing–drift equilibrium until the next event (Fig. 4, left). Each arrival also changes the association along older ancestry axes. Rich newcomers who carry none of an earlier wave’s ancestry lower that wave’s association with wealth at each arrival, eventually reversing its sign (Appendix E). The squared correlation averaged over time is approximately (Appendix E):

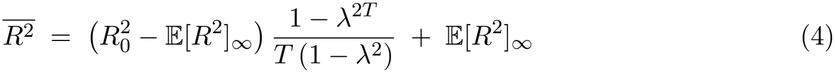

**Figure 4:**
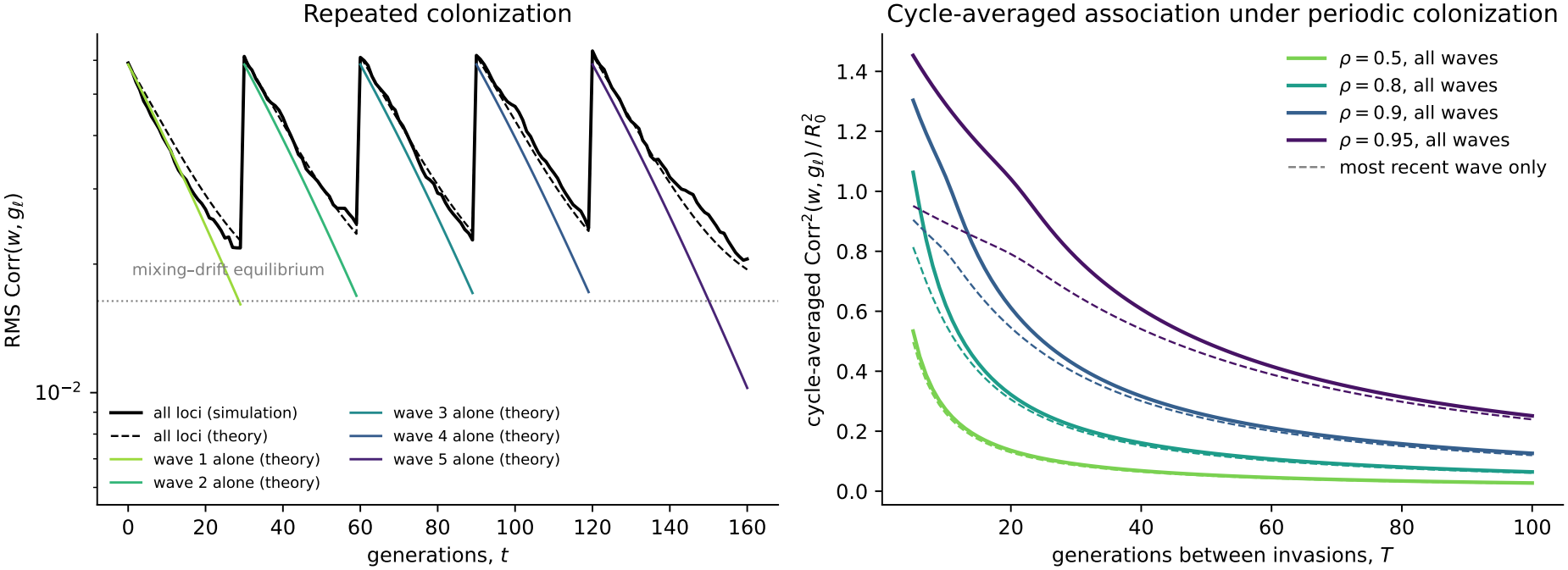
Repeated colonization maintains the association. **Left:** one simulation with invasions every *T* = 30 generations, with *f* = 0.1, *F*_*ST*,0_ = 0.02 at *L* = 300 loci, *ρ* = 0.9, *N* = 4 × 10^4^, *V*_*n*_ = 2, and colonists placed at wealth 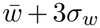. Black: RMS per-locus correlation between current wealth and genotype averaged over all loci, simulated (solid) and from the moment recursion of Appendix E (dashed). Colored: the contribution of each wave alone, until the next wave arrives. Dotted line: mixing–drift equilibrium, Eq. (2) with *N*_*e*_ = *N*. **Right:** deterministic cycle average of the squared correlation in units of 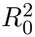 (mixing–drift equilibrium omitted), as a function of the inter-invasion interval *T*, for the same parameters as left and *ρ* ∈ {0.5, 0.8, 0.9, 0.95}. Solid: all waves. Dashed: most recent wave only.

This equation ignores the older axes and the transient inflation of the wealth variance at each arrival. Both of these effects raise the association, so Eq. (4) is in this sense conservative. The association never approaches the equilibrium when the inter-invasion interval is shorter than 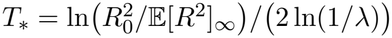, the number of generations for the founder signal 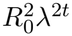 to fall to the equilibrium level. For the elite of Fig. 4 (10% of the population, placed three standard deviations above mean wealth, with *ρ* = 0.9, *F*_*ST*,0_ = 0.02 and *N* = 4×10^4^), *T*_*\**_ ≈ 25 generations (29 when the relaxation of the wealth variance after the invasion is included; Appendix E), and with invasions every *T* ≤15 generations the association summed over all waves averages at least three quarters of its post-invasion value 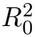 (Fig. 4, right; Appendix E). The association with current wealth is dominated by the most recent axis when events are separated by more than about *T*_*\**_ generations. With intervals of up to 10 generations and *ρ* ≥ 0.9, the older axes add 30–60% to the contribution of the most recent wave (Fig. 4, right).

### 2.6 Sex-biased colonization

Many historical colonization events were likely sex-biased. The Bronze Age expansion of steppe ancestry into Europe, in particular, was probably mediated disproportionately by males [24], although the strength of the X-chromosomal signal is debated [25]. Sex bias leaves a well-characterized signature on X-chromosomal vs autosomal ancestry [80] and also affects the wealth–genotype association. Tracking the X-linked wealth–ancestry covariance separately in the two sexes in an infinite population yields a two-dimensional linear recursion whose matrix has eigenvalues *λ* and −*λ/*2 (Appendix F): the X-linked association decays at the same asymptotic rate *λ* as the autosomal one, after a damped generation-to-generation oscillation characteristic of X-chromosomal admixture dynamics [80]. For a purely male colonist elite the covariance between wealth and X-chromosomal ancestry converges to 2*/*3 of the covariance between wealth and autosomal ancestry (and to 4*/*3 for a purely female one), reflecting the classical weighting of female and male X chromosomes by 2*/*3 and 1*/*3 [50, Eq. 5], [80, Eq. 14]. For X-chromosomal ancestry this weighting holds after a single admixture event but does not hold in general under continuing admixture [80]. Also, in an infinite population, mitochondrial markers carry no founder association for a purely male elite. A persistent X:autosome ratio below one in wealth–ancestry covariances is therefore a signal of a male colonist elite (above one for a female colonist elite). However, a ratio below one could also arise for a trait with direct genetic effects if such effects are scarcer on the X chromosome.

### 2.7 Discrimination

The model so far assumes that wealth shocks are independent of ancestry. Suppose instead that there is discrimination so that earnings depend causally on ancestry or on an ancestry-correlated visible trait. We will model this by letting the offspring wealth shock contain a component 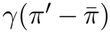, where 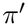 is the ancestry of the offspring, 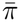 is the population mean, and *γ* is the strength of discrimination. The covariance recursion then gains an additional term

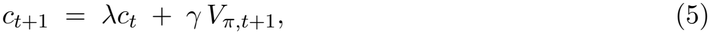

(Appendix G). Eq. (5) is similar to the classical recursion for the genotype–phenotype covariance under cultural transmission with phenotypic assortment, with *γV*_*π*_ in the role of a direct genetic effect [81, 83, 35]. Its equilibrium, Eq. (6) below, was given for random mating by [82] and with phenotypic assortment, for standardized variables, by [35, Eq. 67] (see also the fixed-point equations of [84]). We derive it for our model in Appendix G. In the idealized model with an infinite population and genome the increase is transient, because *V*_*π*_ itself decays. However, if ancestry variance is held at a constant level 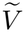 (e.g., through population structure), Eq. (5) approaches an equilibrium covariance

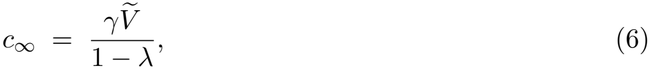

This equilibrium covariance carries the factor 1*/*(1 − *λ*) = 2*/*(1 − *ρ*), which assortative mating raises by 1*/*(1 − *ρ*) relative to random mating. This result is similar to economic models of intergenerational mobility and group inequality with a constant group-specific advantage in each generation. In these models, the advantage accumulates to an equilibrium value 1*/*(1 − *λ*) times larger, where *λ* is the fraction of parental advantage passed on [85, 86], which in our model is set by assortment. Discrimination thus maintains a genotype–wealth association with no further invasions for as long as ancestry variance is held at 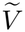. This effect might appropriately describe the admixed populations of the Americas, although the recency of admixture and ancestry-related assortative mating [62] also contribute. In the Americas, European genetic ancestry remains correlated with socioeconomic position fifteen to twenty generations after colonization [87, 88, 89] and skin pigmentation is predictive of socioeconomic position [90]. When discrimination operates on a genetically determined visible trait such as pigmentation, the resulting genotype–wealth association at the loci encoding the trait is formally causal in that the genotype determines the trait that society rewards or penalizes.

While discrimination on a genetically determined trait can generate strong correlations between genotypes and social traits, in an infinite population at equilibrium the associations appear only where the trait is encoded. Let the shock component be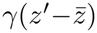, with 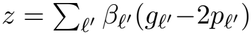, where 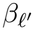 and 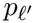 are the effect size and allele frequency at locus *ℓ*^*′*^. In an infinite population, to leading order in *γ* (Appendix G), the covariance at a causal locus equilibrates at

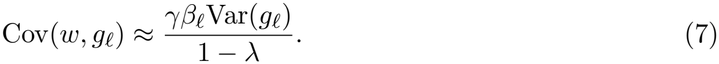

Because Var(*g*_*ℓ*_) is maintained by Mendelian segregation whereas ancestry variance decays, in an infinite population this covariance persists at causal loci, whereas the ancestry-borne association at unlinked loci decays, asymptotically by *λ* per generation (Appendix G). Discrimination on a visible trait such as skin pigmentation therefore asymptotically concentrates the wealth–genotype association at the loci affecting that trait and their linkage neighborhoods, and in GWAS it would likely be detected as effects concentrated around those loci. An exception is discrimination on descent itself such as in caste systems, or other similar legal or social systems.

### 2.8 Genotype–wealth associations in GWAS and heritability estimates

Single-marker association statistics can remain large for generations: at GWAS sample size *n* = 500,000, the expected *χ*^2^ is 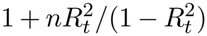 (Appendix B). For *F*_*ST*,0_ = 0.01 and *ρ* = 0.95 in an infinite population (*R*_*t*_ = *R*_0_*λ*^*t*^), E[*χ*^2^] is more than an order of magnitude larger than the genome-wide significance threshold for the entire first forty generations after a merger (Fig. 5, left).

**Figure 5:**
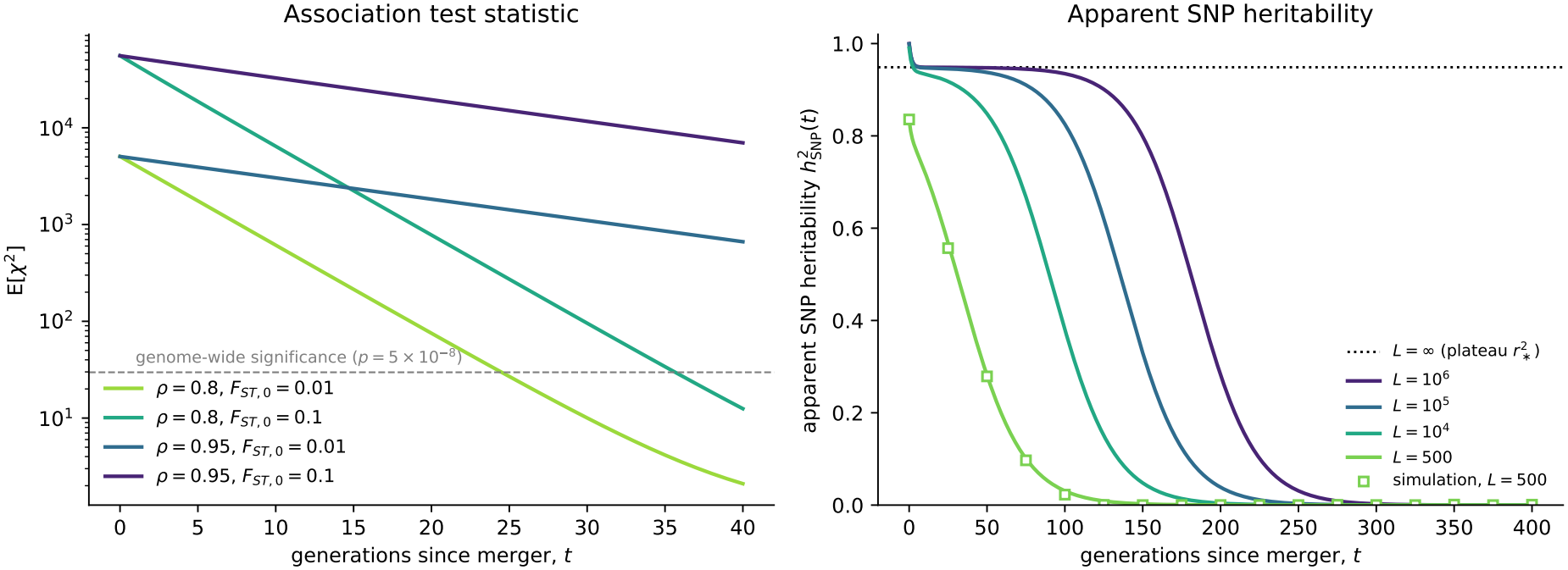
Association statistics and apparent heritability with no causal genetic effects. **Left:** expected single-marker association statistic E[*χ*^2^] on log scale at *n* = 500,000 for four (*ρ, F*_*ST*,0_) scenarios after an equal merger based on Eq. (12), i.e., the infinite-population model. Dashed line: genome-wide significance threshold. Because *F*_*ST*,0_ is taken equal at all markers (Section 2.1), the curves apply at all allele frequencies. **Right:** apparent SNP heritability of wealth from infinite-population theory, Eq. (9) (lines), for *ρ* = 0.95, *F*_*ST*,0_ = 0.01, and marker panels of size *L*, on an extended time axis. Dotted line: the *L* → ∞ equilibrium 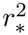. Squares: one simulation of an equal merger (*L* = 500, *N* = 20,000, *V*_*n*_ = 2, Mendelian transmission) with an explicit genotype-based ancestry predictor.

In a genome-wide association study of a random sample of *n* ≤ *N* individuals from the population, the 1*/N* term of Eq. (2) cancels, and the mixing–drift equilibrium without elite over-reproduction implies an expected test-statistic inflation of

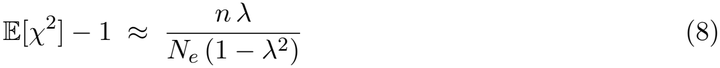

(*nλ/*(*N* (1 − *λ*^2^)) when *N*_*e*_ = *N*) at every locus in the genome. This is inflation from cryptic relatedness, which is linear in sample size and the same (in expectation) at every unlinked marker [43, 42, 44]. Here it is expressed for a non-genetic trait as a function of *λ*. It is analogous to the sum over classes of relatives in [42, Eq. 14], and to the excess over one of the LD-score-regression intercept [45, Eq. 1]. We will explore this further in Section 2.9.

The ancestry structure maintained by assortment (Section 2.3) produces an apparent SNP heritability of wealth: for an equal merger in an infinite population, under the linear approximation of Appendix B, the proportion of the population variance in wealth explained by the best linear genomic predictor built from *L* markers is approximately

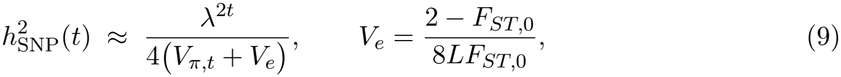

where *V*_*e*_ is the error variance of the best linear estimate 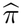 of an individual’s ancestry from the *L* markers, the inverse of their summed Fisher information on ancestry [65, Eq. 5] (Appendix B). While *V*_*π,t*_ ≫ *V*_*e*_, Eq. (9) is close to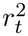, which falls from one toward its equilibrium, at most 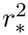 (0.78, 0.89 and 0.95 for *ρ* = 0.8, 0.9 and 0.95). Once *V*_*π,t*_ *< V*_*e*_ it decays by a factor *λ*^2^ per generation. With *L* = 10^4^–10^6^ markers and *F*_*ST*,0_ = 0.01 the plateau lasts about 90–180 generations at *ρ* = 0.95 and 23–45 generations at *ρ* = 0.8 (Appendix B; Fig. 5, right). In a finite population the squared correlation of wealth with the ancestry estimate 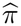 of Eq. (9) (fixed marker weights) does not fall to zero but settles near the mixing–drift equilibrium E[*R*^2^]_*∞*_ of Eq. (2), e.g., about 0.002 for *N* = 10^4^ and *ρ* = 0.95 in simulations (Appendix B).

SNP-heritability estimators that regress phenotypic similarity on genome-wide relatedness, such as Haseman–Elston regression [102] and GREML [103], behave differently. In a finite population they are also inflated at the mixing–drift equilibrium, because cryptic relatives share both wealth and marker alleles. At the mixing–drift equilibrium without elite over-reproduction, with *L* unlinked markers, the Haseman–Elston estimate of SNP heritability from a random sample is approximately [*λ/*(1−*λ*^2^)]*/*(*N*_*e*_*/L*+2*/*3), independent of the sample size (Appendix H, Eq. (20)). For dense panels (*L* ≫ *N*_*e*_) it approaches 3*λ/*(2(1 − *λ*^2^)). REML estimates cannot exceed one. They were below the Haseman–Elston estimate except in small samples with weak assortment (*n* = 500, *ρ* = 0.5; Table 1). This contribution of cryptic relatives is absent from analyses of multi-generational shared environments that assume nominally unrelated pairs share no environment [66].

**Table 1:** SNP-heritability estimates of wealth at the mixing–drift equilibrium. Individual-based simulations of the model with rank matching, *V*_*n*_ = 2 and no elite over-reproduction (*s* = 0), started without founder differentiation and run for 100, 150 and 250 generations at *ρ* = 0.5, 0.8 and 0.95. Genotypes at unlinked markers have no effect on wealth, so the true SNP heritability is zero. *N* : population size. *n*: individuals sampled at random. *L*: markers in the genetic relationship matrix. pred.: Eq. (20) with *N*_*e*_ = *N*. HE: Haseman–Elston estimate. REML: restricted maximum likelihood estimate (bounded by one). Subscript pc: with the 10 leading principal components of the same relationship matrix as fixed effects. Subscript r: after removing one member of each pair with relationship above 0.025 (computed with *L* = 50,000). Means over 3 replicate populations.

|  |  |  | *L* = 5,000 |  |  |  | *L* = 50,000 |  |  |  |  |  |
| *N* | *n* | *ρ* | pred. | HE | HE<sub>r</sub> | REML | pred. | HE | HE<sub>pc</sub> | HE<sub>r</sub> | REML | REML<sub>pc</sub> |
|---|---|---|---|---|---|---|---|---|---|---|---|---|
| 10<sup>4</sup> | 10,000 | 0.5 | 0.64 | 0.63 | 0.06 | 0.42 | 1.98 | 1.96 | 1.89 | 1.91 | 0.93 | 0.93 |
| 10<sup>4</sup> | 2,000 | 0.5 | 0.64 | 0.64 | 0.07 | 0.53 | 1.98 | 2.01 | 1.79 | 1.27 | 1.00 | 1.00 |
| 10<sup>4</sup> | 500 | 0.5 | 0.64 | 0.65 | -0.19 | 0.68 | 1.98 | 2.15 | 1.43 | 0.85 | 1.00 | 1.00 |
| 10<sup>4</sup> | 10,000 | 0.8 | 1.78 | 1.80 | 1.20 | 0.56 | 5.47 | 5.40 | 1.29 | 10.7 | 1.00 | 0.85 |
| 10<sup>4</sup> | 2,000 | 0.8 | 1.78 | 1.76 | 1.41 | 0.82 | 5.47 | 5.27 | 3.39 | 10.8 | 1.00 | 1.00 |
| 10<sup>4</sup> | 500 | 0.8 | 1.78 | 1.71 | 0.88 | 1.00 | 5.47 | 5.34 | 3.85 | 10.1 | 1.00 | 1.00 |
| 10<sup>4</sup> | 10,000 | 0.95 | 7.41 | 7.19 | 6.34 | 0.66 | 22.8 | 20.9 | 0.77 | 53.0 | 1.00 | 0.72 |
| 10<sup>4</sup> | 2,000 | 0.95 | 7.41 | 7.29 | 6.45 | 0.99 | 22.8 | 21.1 | 1.10 | 53.7 | 1.00 | 0.99 |
| 10<sup>4</sup> | 500 | 0.95 | 7.41 | 7.45 | 5.98 | 1.00 | 22.8 | 22.1 | 4.66 | 46.7 | 1.00 | 1.00 |
| 5 × 10<sup>4</sup> | 10,000 | 0.8 | 0.44 | 0.42 | 0.25 | 0.32 | 2.84 | 2.75 | 2.60 | 2.38 | 1.00 | 1.00 |
| 5 × 10<sup>4</sup> | 2,500 | 0.8 | 0.44 | 0.41 | 0.25 | 0.37 | 2.84 | 2.85 | 2.57 | 2.28 | 1.00 | 1.00 |
| 5 × 10<sup>4</sup> | 10,000 | 0.95 | 1.85 | 1.74 | 1.46 | 0.55 | 11.8 | 11.3 | 0.87 | 14.6 | 1.00 | 0.71 |
| 5 × 10<sup>4</sup> | 2,500 | 0.95 | 1.85 | 1.84 | 1.49 | 0.81 | 11.8 | 11.6 | 2.59 | 14.8 | 1.00 | 1.00 |

Because educational attainment is correlated across mates [72] and assortment occurs across correlated traits [14], we conjecture that assortment on one socially transmitted trait also induces non-causal genotype associations, genetic correlations and apparent heritability for traits correlated with it.

### 2.9 Correction for population structure in GWAS

Modern association studies correct for population structure using principal components (PCs) as covariates [92], kinship-matrix random effects in a linear mixed model (LMM) [93, 94], or division of all test statistics by a common factor as in genomic control [43] or by using the intercept of LD score regression [45]. We here explore the degree to which these methods for correcting for structure also eliminate false positives due to the factors discussed in this paper (Appendix H).

i. *The founder association* (infinite-population model). In the infinite population limit after a merger, wealth is associated with each marker only through the ancestry proportion *π*, even with elite over-reproduction or discrimination on descent (Appendix H). In practice *π* is estimated, usually by leading PCs of the tested markers themselves. This removes the founder association from single-marker tests, from the Haseman–Elston estimate of SNP heritability, and from polygenic scores computed from the same markers (Appendix H; cf. [68, Eq. A9]). The removal is exact for the inverse-variance ancestry estimate and approximate for the leading PC. PCA detects an ancestry axis [91] at signal strengths about 10-fold below those needed for genome-wide-significant hits (about 6 × 10^4^ independent markers, *n* = 500,000), so, at markers less than about 10-fold more differentiated than the genome average, confounding strong enough to produce hits is also detectable by PCA (Appendix H). Repeated colonization creates one ancestry axis per wave (Eq. (15)). In simulations of five waves, 10 PCs reduced the mean *χ*^2^ from 25.5 to 1.9, with 1–2 markers per replicate remaining significant at 5 × 10^*−*8^ (Appendix H). Sex-biased colonization makes the wealth association of X-chromosomal ancestry differ from that of autosomal ancestry (Appendix F).
ii. *The mixing–drift equilibrium* (finite population). In a finite population at equilibrium, the association is driven by relatives within the sample. Without elite over-reproduction, the statistic at every unlinked marker is approximately the same multiple of a 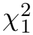 variable (Table 4, *s* = 0), with mean given by Eq. (8), so genomic control, the LD-score intercept and an LMM whose relationship matrix includes the tested markers [104, Eq. 2] remove it (Appendix H). An LMM whose relationship matrix excludes the tested markers, as in leave-one-chromosome-out analyses [101], left some inflation in whole-population samples (mean *χ*^2^ 1.2–2.2, up to 8 markers significant at 5 × 10^*−*8^; Table 2). PCs remove it only where PCA finds the wealth direction, the leading eigenvector of the sample’s expected relationship matrix. This requires the excess mean *χ*^2^ of Eq. (8), *nλ/*(*N*_*e*_(1 − *λ*^2^)), to exceed about 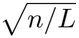 (Appendix H). In simulations sampling a whole population of *N* = 10^4^, 10 PCs reduced the mean *χ*^2^ from 20 to 1.8 at *ρ* = 0.95 but hardly at *ρ* = 0.5 (2.73 to 2.67). For a sample of *n* = 4.5 × 10^5^ people, the size of a large biobank, drawn from a marriage pool with *λ* = 0.70–0.79 [2, 5] and an assumed *N*_*e*_ of 10^6^–2.7 × 10^7^, Eq. (8) places the excess below the PCA detection threshold, so PCs are not expected to remove it (Appendix H). Heritability estimates are not protected in the same way as individual SNP statistics. With 10 PCs (*L* = 50,000), the Haseman–Elston estimate, Eq. (20), fell by 78–96% at *ρ* = 0.95, 5–76% at *ρ* = 0.8 and 4–33% at *ρ* = 0.5, and REML fell only at *ρ* ≥ 0.8 with *n* = 10^4^ (Table 1). Excluding one member of each pair related above 0.025 [103], which roughly removes relatives up to second cousins, removes about a fraction 1 − *λ*^6^ of the numerator of the Haseman–Elston estimate but removes most of the relatives’ contribution to its denominator (Appendix H). In simulated populations (*n* = *N* = 10^4^), the Haseman–Elston estimate after this exclusion was lower than with all pairs when relationships were estimated from 5,000 markers, but higher at *ρ* ≥ 0.8 with 50,000 markers (Table 1). LD score regression assigns the equilibrium to its intercept, so its heritability estimate is not inflated, provided recent relatedness is not correlated with LD score [45] (Appendix H). In whole-population simulations (*N* = 10^4^, generation 4,000, *ρ* = 0.95, rank matching, *s* = 0.02–0.1; Table 4), elite over-reproduction multiplied the uncorrected excess mean *χ*^2^ four- to tenfold and roughly doubled the Haseman–Elston estimate, but added nothing after correcting using PCs or LMMs. If over-reproduction stops, the excess of the mean *χ*^2^ over its value at *s* = 0 decays by a factor of about *λ*^2^ per generation under rank matching (simulated 0.95 and 0.85 at *ρ* = 0.95 and 0.8, against *λ*^2^ = 0.95 and 0.81; Appendix H).
iii. *Discrimination on a visible trait* creates associations at the loci that encode the trait and in their linkage neighborhoods (Section 2.7). They are not carried by ancestry at equilibrium in an infinite population (Eq. (7)), so ancestry adjustment does not remove them, and association tests cannot tell them from causal effects. *Within-family designs* remove all of these except the last. Conditional on parental genotypes, Mendelian segregation is independent of all shocks to wealth [105, 106], so the within-sibling association is exactly zero unless wealth depends on a trait or ancestry proportion that differs between siblings (Appendix H).

**Table 2:** Single-marker association tests of wealth at the mixing–drift equilibrium. Individual-based simulations as in Table 1 (*N* = 10^4^, rank matching, *s* = 0), with 20,000 tested unlinked markers and 10,000 (or, in a second set of runs, 50,000) further markers used only for relationship matrices. *n* individuals sampled at random. Cells: mean *χ*^2^ over the tested markers (expected 1 without association) and, in parentheses, the number of tested markers significant at 5 × 10^−8^ (expected 0.001). Eq. (8): predicted mean *χ*^2^ with *N*_*e*_ = *N*. PCs: 10 leading principal components of a relationship matrix built from all markers, tested ones included. LMM: linear mixed model with a relationship matrix built from the further markers only (*L*_*G*_ of them) or from all markers. Means over 3 replicate populations.

| *ρ* | *n* | Eq. (8) | uncorrected | PCs | LMM, *L<sub>G</sub>* = 10<sup>4</sup> | LMM, *L<sub>G</sub>* = 5 × 10<sup>4</sup> | LMM, all markers |
|---|---|---|---|---|---|---|---|
| 0.5 | 10,000 | 2.71 | 2.73 (18) | 2.67 (15) | 1.64 (0.0) | – | 1.00 (0.0) |
| 0.5 | 1,000 | 1.17 | 1.18 (0.0) | 1.16 (0.0) | 1.11 (0.0) | – | 1.00 (0.0) |
| 0.8 | 10,000 | 5.74 | 5.70 (460) | 2.18 (5.7) | 1.96 (1.7) | 1.23 (0.0) | 1.00 (0.0) |
| 0.8 | 1,000 | 1.47 | 1.46 (0.0) | 1.35 (0.0) | 1.12 (0.0) | 1.01 (0.0) | 1.00 (0.0) |
| 0.95 | 10,000 | 20.75 | 20.38 (4,527) | 1.77 (0.3) | 2.16 (8.3) | 1.24 (0.0) | 1.00 (0.0) |
| 0.95 | 1,000 | 2.97 | 2.98 (29) | 1.20 (0.0) | 1.12 (0.0) | 1.02 (0.0) | 1.01 (0.0) |

**Table 3:** Elite over-reproduction: equilibrium level and structure. Individual-based simulations (*N* = 10^4^, 4 replicates per row) with fertility gradient *s* under rank matching or stochastic rank matching, summarized over generations 1,000–4,000. *N* E[*R*^2^]: population size times the expected squared wealth–genotype correlation of an unlinked marker, computed from the pedigree kinship matrix. Columns: mean, and means over generations 1,000–2,500 / 2,500–4,000. *N*_*e*_: harmonic mean of the effective size from the per-generation loss of heterozygosity expected from the pedigree kinship (over the last 10 generations, recorded every 10 generations). Predicted: *N/*(1+*Q*^2^*s*^2^) with *Q* = 2*/*(1−*ρ*) [55, Eqs. 35–37, with *C*^2^ = *s*^2^]. Leading eigenvector: share of the excess mean *χ*^2^ (*y*^*⊤*^Θ*y/n* − 1) carried by the leading eigenvector of the pedigree relationship matrix Θ of a random sample of 2,000, and its correlation with wealth. Top-10 ancestors: share of the current population’s genome expected from the 10 largest contributors 100 generations back, their mean wealth in standard deviations above the mean of their generation, and the correlation between an individual’s share from them and the individual’s wealth.

|  |  |  | *N*𝔼[*R*<sup>2</sup>] |  | *N<sub>e</sub>* |  | leading eigenvector |  | top-10 ancestors |  |  |
| *ρ* | *s* | pairing | mean | halves | simulated | predicted | share | corr. | genome (%) | wealth | corr. |
|---|---|---|---|---|---|---|---|---|---|---|---|
| 0.95 | 0 | rank | 21 | 21 / 21 | 9,968 | – | 0.93 | 0.92 | 0.7 | 0.0 | -0.06 |
| 0.95 | 0.02 | rank | 79 | 87 / 70 | 1,161 | 6,098 | 0.95 | 0.89 | 4.2 | 3.2 | 0.92 |
| 0.95 | 0.05 | rank | 179 | 171 / 187 | 158 | 2,000 | 0.99 | 0.95 | 20.0 | 3.0 | 0.98 |
| 0.95 | 0.1 | rank | 177 | 190 / 164 | 88 | 588 | 0.99 | 0.94 | 35.5 | 2.9 | 0.94 |
| 0.95 | 0.05 | stochastic rank | 35 | 35 / 35 | 1,378 | 2,000 | 0.97 | 0.92 | 6.2 | 2.6 | 0.96 |
| 0.8 | 0.1 | rank | 101 | 101 / 102 | 97 | 5,000 | 0.98 | 0.88 | 33.4 | 3.9 | 0.92 |

**Table 4:** Elite over-reproduction: association tests and heritability estimates. Simulations of Table 3, with the whole population (*n* = *N* = 10^4^) analyzed at generation 4,000 with 20,000 tested markers and 50,000 further markers, seeded 300 (rows with *s* ≥ 0.05 under rank matching) or 600 generations earlier. Mean *χ*^2^ uncorrected. Genomic-control factor (median *χ*^2^*/*0.455) divided by the mean *χ*^2^ (one for a scaled 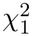 distribution). Mean *χ*^2^ after 10 PCs (from all markers), after an LMM with a relationship matrix from the further markers only, and after an LMM with all markers. HE: Haseman–Elston estimate with the relationship matrix of the further markers, without and with 10 PCs. Means over 4 replicates.

| *ρ* | *s* | pairing | uncorrected | GC factor/mean | PCs | LMM, further | LMM, all | HE | HE +PCs |
|---|---|---|---|---|---|---|---|---|---|
| 0.95 | 0 | rank | 19.9 | 1.01 | 1.77 | 1.24 | 0.99 | 20.1 | 0.79 |
| 0.95 | 0.02 | rank | 81.9 | 1.18 | 1.77 | 1.27 | 1.01 | 42.8 | 0.40 |
| 0.95 | 0.05 | rank | 195.3 | 1.33 | 1.69 | 1.22 | 1.00 | 35.8 | 0.18 |
| 0.95 | 0.1 | rank | 117.1 | 1.24 | 1.72 | 1.20 | 1.00 | 44.3 | 0.29 |
| 0.95 | 0.05 | stochastic rank | 34.0 | 1.04 | 1.83 | 1.25 | 1.00 | 31.1 | 0.78 |
| 0.8 | 0.1 | rank | 103.2 | 1.24 | 1.96 | 1.20 | 1.00 | 41.8 | 0.45 |

## 3 Discussion

Our analysis attempts to connect mechanistic admixture theory with cultural transmission theory. Mechanistic admixture theory characterizes how assortative mating by ancestry retards the decay of admixture linkage disequilibrium and ancestry variance [33, 129, 34]. Cultural transmission theory characterizes the kinship correlations a socially inherited trait generates [11, 10, 118] and its association with genotype [130]. Assortative mating and ancestry variance bias marker-based heritability estimators [71, 70], and in a marriage-market model in which spouses trade status against a genetic endowment, the trade creates a genotype–status covariance without direct genetic effects [39]. In this paper, we consider both the transient dynamics, in which the covariance originates in the founding event and assortative mating slows its decay, and the equilibrium maintained by drift and assortative mating. We analyze a model in which wealth is transmitted entirely socially and ask what genotype–wealth associations demography alone can generate.

In an infinite population, the association created by a merger decays by a factor (1 + *ρ*)*/*2 per generation, with a half-life of 2–7 generations for *ρ* ≈ 0.4–0.8 and of tens of generations for *ρ* ≥ 0.9. In a finite population without elite over-reproduction, it decays to the mixing–drift equilibrium of Eq. (2), at which heritability estimates from molecular markers remain inflated (Section 2.8). In simulations, elite over-reproduction raised the association long after the merger, and more so under deterministic rank matching than under stochastic rank matching (Section 2.4). Repeated colonization at intervals shorter than *T*_*∗*_ keeps the association above the equilibrium (Section 2.5). Discrimination on ancestry maintains it for as long as ancestry variance persists (Section 2.7).

The factor (1 + *ρ*)*/*2 that governs the decay is algebraically identical to the factor (1 + *ρ*_*g*_)*/*2, with *ρ*_*g*_ the correlation between the additive genetic values of mates, which governs the decline of kinship correlations in Fisher’s model and its assortative-mating generalizations [6, 32]. This is the pattern that Clark [5] documents across four centuries of English lineages and interprets genetically, and that his critics attribute to cultural transmission [8, 112], using models of cultural transmission [10, 11]. In our model, purely social inheritance produces the same parent–offspring factor, (1 + *ρ*)*/*2. Furthermore, social inheritance produces genome-wide-significant marker associations and, under strong assortment, large apparent SNP heritabilities and predictive polygenic scores. The use of molecular data can distinguish between social and genetic inheritance, but only in designs that exploit the randomization of Mendelian segregation within families [17, 18, 106], where the causal effects will appear as direct genetic effects. However, even family-based designs cannot separate causal effects from discrimination on a heritable visible trait (Section 2.9). In the largest family-based analysis of a phenotype closely related to wealth (income), Kweon et al. [19] find that an income polygenic score explains 1–5% of income variance, of which only a quarter is direct. These results are consistent with an association that is mostly not direct, and could be consistent with confounding due to social inheritance. Adoption studies find that children’s wealth is associated much more strongly with that of their adoptive than of their biological parents [113], and that adoptive parents’ wealth is passed on to adopted children [114], providing further evidence compatible with a largely non-genetic intergenerational transmission of wealth.

There are several limitations to the results we present in this paper. We ignore the variance in *V*_*π*_ due to stochastic recombination [74, 75], so *r*_*∗*_ and the plateau of the apparent SNP heritability at about 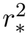 (Eq. (9)) are upper bounds (Section 2.3), whereas the covariance that discrimination adds each generation, *γV*_*π,t*+1_ (Eq. (5)), is underestimated. The mixing–drift equilibrium depends on offspring-number variance only through *N*_*e*_ when offspring number is independent of wealth. With wealth-dependent fertility (e.g., elite over-reproduction) *N*_*e*_ is reduced further, under rank matching far below the predictions of classical formulas [53, 55, 56], and Eq. (2) with that *N*_*e*_ then overstates the equilibrium at *s* ≥ 0.05 (Section 2.4). The finite-population results for heritability estimates and structure correction (Sections 2.8 and 2.9) assume unlinked markers. Linkage in real genomes will alter their magnitude. The model assumes a single panmictic marriage market of size *N*, where real marriage markets are structured and overlapping. The mixing–drift contribution to heritability estimates depends on the effective size of the marriage pool. For a biobank-sized sample (*n* = 4.5 × 10^5^, off-diagonal GRM variance 2 × 10^*−*5^ [109]) from a marriage pool with *λ* = 0.70–0.79, Eq. (20) gives 0.003–0.013 for *N*_*e*_ = 8 × 10^6^–2.7 × 10^7^ [97] and 0.07–0.10 for *N*_*e*_ = 10^6^ (Appendix H).

Whether the associations we model should be called “dynastic effects” depends on the definition used. In one usage, dynastic effects are indirect genetic effects of parents and more distant relatives. Relatives’ genotypes affect their own phenotypes and, through them, the environment of the offspring [115, 106]. Under this definition the trait must have a genetic cause, and population stratification and assortative mating are separate sources of bias. Nivard et al. [116] instead define dynastic effects broadly, as any social or historical process other than nurture that makes parental genotype correlate with offspring outcomes, explicitly including population stratification and assortative mating. Without discrimination on a heritable visible trait, the associations in our model are dynastic effects in the second sense but not in the first, since genotype then has no effect on wealth in the model.

The predictions of the models of social inheritance we have entertained here depend strongly on the degree of assortative mating, *ρ*. Modern direct estimates of correlations between spouses are moderate, in general about 0.5 for educational attainment [117, 118], 0.04–0.4 for parental or pre-marital wealth [119, 120], and 0.2–0.44 for the occupational status of spouses’ fathers in England since 1837 [121]. However, correlations between single, noisy measures understate assortment on the persistent status they reflect. Models that correct for this bias put the correlation between spouses in underlying status at 0.75–0.8 [121, 118]. In our model the parent–offspring correlation in wealth equals the decay factor *λ*, so estimates of this correlation can also be used to get an implied estimate of *ρ*. Surname-based estimates of the parent–offspring correlation in underlying status are 0.70–0.79 [2, 5], although they are contested [122]. Converting them to *ρ* = 2*λ* − 1, however, assumes full inheritance of midparent wealth and no measurement error. Which value applies also depends on what *w* represents: if it is underlying status, the higher estimates of *ρ* apply, but associations with measured wealth are then correspondingly weaker, because measured wealth tracks underlying status only imperfectly. We therefore take *ρ* ≈ 0.4–0.9 as the empirically relevant range, corresponding to half-lives (infinite population) of 2–14 generations in models without elite over-reproduction. The question is whether these parameter values are relevant for modern studies of heritability.

Many human populations have histories dominated by repeated colonization events, with the history of Britain providing one prominent example. However, the latest colonization, the Norman conquest, happened more than 30 generations ago. Nonetheless, Norman-derived surnames were still overrepresented among Oxford and Cambridge students in 2010–2012, 28 generations after 1170 [4]. Clark and Cummins [4] estimate a persistence of 0.93, corresponding to our *λ*, although they warn that this estimate may be inflated by elites adopting Norman surnames. As surnames are initially fully differentiated, equivalent to 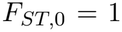 in a genetic model, and the wealthy had higher fertility in pre-industrial England [46, 47], a clear correlation between Norman names and elite status remains even after 28 generations. For genetic markers with *F*_*ST*,0_ ≈ 0.01, the per-marker correlation after 28 generations is at most 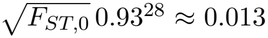 (Eq. (12)). This is much smaller than for surnames, but it nonetheless has the potential to affect genome-wide studies, even if a distinct Norman autosomal component might be undetectable, or difficult to distinguish from other sources, using standard population genetic approaches [78, 77].

The recent history of the Americas is another famous example of colonization. With *F*_*ST*,0_ ≈ 0.11–0.14 between continental populations, a relatively recent colonization, strong assortative mating often enforced legally or structurally, and substantial wealth differentials between founding groups, the genotype–trait correlation will be dominated by the colonization and admixture. If we assume *t* ≈ 12–20 we obtain founder-derived per-locus correlations of 0.04–0.21 for *ρ* = 0.8–0.9 and an equal merger. Without adjustment for ancestry, this would result in enormous expected test statistics. The value of *t* ≈ 12–20 is probably very conservative, certainly for the US, where most of the immigration (voluntary or forced through enslavement) into the country has happened over the past 300 years (≈ 10 generations).

The association of individual ancestry proportion with socioeconomic status observed in Latin America [89, 87] corresponds in the model to Corr(*w, π*), which decays more slowly than the per-locus correlation (Section 2.3). These gradients can be a consequence of the founding events, but may also be sustained in the model by discrimination (Section 2.7) or by assortment on ancestry itself [62].

With caste-like endogamy represented by *ρ* → 1, the association decays only slowly (half-life ≈ 140 generations at *ρ* = 0.99 in an infinite population) over the ∼60–140 generations documented in South Asia [26].

For populations not affected by recent colonizations, apparent correlations between social traits and genotypes, in the absence of causal effects, survive by several other mechanisms. First, there can be socioeconomically selective internal migration [16], which probably contributes to regional socioeconomic clustering of trait-associated alleles. Secondly, as demonstrated in this paper, drift and assortative mating generate an equilibrium with nonzero trait–genotype correlations in the absence of colonizations. The effect is further enhanced by elite over-reproduction. Finally, discrimination will act to further enhance the correlation. These factors make slightly different predictions about the data. Appearance-based discrimination concentrates the association at the loci encoding the discriminated trait and their linkage neighborhoods. The associations observed in European-ancestry biobanks are genome-wide, diffuse and aligned with fine-scale geographic and ancestry structure [16, 125], and are compatible with the demographic mechanism. However, the one genome-wide-significant locus for the component of income not shared with education lies in a pigmentation-associated region [19], which the authors suggest may reflect population stratification but could also reflect appearance-based discrimination (Section 2.7).

For statistical genetics, the main conclusions are outlined in Sections 2.8 and 2.9. In a model without any causal effects, population-based heritability estimates and polygenic-score gradients for an assorted, socially transmitted trait can be substantial. This supports the arguments of Feldman and Lewontin [126] that heritability estimates do not partition causes. The association created by a merger and the association at the mixing–drift equilibrium respond differently to correction. In an infinite population, ancestry covariates computed from the tested markers remove the founder association from single-marker tests, Haseman–Elston estimates and polygenic scores. In simulations of a finite population at the mixing–drift equilibrium, genomic control and a mixed model including the tested markers removed the inflation of single-marker tests, with some inflation remaining if the tested markers were left out of the relationship matrix. However, Haseman–Elston and REML estimates of heritability remained well above zero after correction with principal components (Table 1). In real genomes we expect recent, pedigree-generated structure such as the mixing–drift equilibrium to be carried disproportionately by rare variants and long segments shared identical by descent, which common-variant PCs and GRMs capture poorly [127, 15, 100]. There are some suggestions from empirical analyses that this effect might dominate population-based heritability estimates. Wainschtein et al. [99] found that uncorrected whole-genome heritability estimates for educational attainment and fluid intelligence were significantly inflated by fine-scale geographical structure not fully captured by principal components. This is consistent with assortative mating within local marriage markets, although the authors point to traits involved in migration patterns.

Without discrimination on a heritable visible trait, the within-family association is zero in the model (Section 2.9), so family-based studies provide the most direct way of separating causal effects (including discrimination) from other confounders [17, 18, 106, 19, 128]. Most such studies find associations attenuated, but not eliminated, within families, although in a sibling analysis of wealth in the Wisconsin Longitudinal Study the educational-attainment polygenic score association was not detectably attenuated [107]. In Mexico City, by contrast, Indigenous American ancestry is associated with educational attainment across families, but no association was detected within families [108].

This paper adds to the substantial existing literature that describes factors that may inflate naive heritability estimates in the presence of social transmission of wealth or other traits. As argued in many previous studies (e.g., [126]), patterns of inheritance, or population-level associations, cannot distinguish between social and genetic causal factors. Only family-based studies have the potential to do so, but even in these studies genotype–environment interactions, such as discrimination based on skin pigmentation, are absorbed as genetic variance. Robustly estimating the relative contributions of genetics and social factors remains a challenge in economic, sociological, and genetic research.

## Code availability

The code that reproduces all simulations, figures and numerical results is available at https://github.com/ras-nielsen/wealth-genotype-colonization.

## Acknowledgements

This research was assisted by various versions of Claude, up to Fable 5.2. All non-trivial mathematical results were produced by Claude and the mathematical appendices were partly AI written. RN takes full responsibility, but not credit, for the contents of this paper.

## Appendices

### A Model definition

For completeness, we will start by re-stating the model assumptions. Appendix I provides an overview of the notation used.

#### Population and initial state

We assume discrete, non-overlapping generations *t* = 0, 1, 2, …. Deterministic moment recursions are used to obtain equilibrium values in the infinite-population limit. Finite-population results assume a constant population size *N*. At *t* = 0 a colonist group *B* (at a fraction *f*) merges with a resident group *A* (at a fraction 1 − *f*). Individual *i* carries wealth *w*_*i*_ defined initially, at *t* = 0, as 1 for *B* and 0 for *A*. Individuals from *A* and *B* have ancestry fractions, *π*_*i*_ ∈ [0, 1], of 0 and 1 for *A* and *B*, respectively, and genotypes *g*_*iℓ*_ ∈ {0, 1, 2} (number of copies of the reference allele) at *L* unlinked biallelic markers. The initial values of the moments are *V*_*w*,0_ = *V*_*π*,0_ = *c*_0_ = *f* (1 − *f*), where *c*_*t*_ = Cov(*w, π*)_*t*_.

#### Markers

We assume founder allele frequencies *p*_*A,ℓ*_ and *p*_*B,ℓ*_, and define *δ*_*ℓ*_ = *p*_*B,ℓ*_ − *p*_*A,ℓ*_, 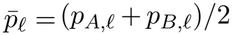, and *q* = 1 − *p* for any frequency *p*. The initial differentiation *F*_*ST*,0_ (Section 2.1) is taken equal across loci, so 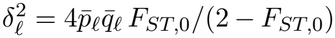. In simulations 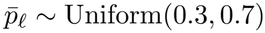 independently across loci and the sign of *δ*_*ℓ*_ is + or − with probability 1/2, independently across loci. Of the *N* founders, *f N* chosen at random are colonists (group *B*) and the rest residents (group *A*). A founder’s genotype at marker *ℓ* is the union of two independent allele copies, each the reference allele with probability *p*_*A,ℓ*_ or *p*_*B,ℓ*_ according to the founder’s group. Thereafter each offspring receives one randomly chosen allele from each parent (Mendelian transmission), so, for *s* = 0 (see Appendix D), allele frequencies change only by drift, through random offspring numbers and Mendelian segregation. With *s >* 0 they also shift with mean ancestry (Appendix D). We do not model mutation, selection, or linkage and generally assume no population structure.

#### Transmission

Offspring receive wealth 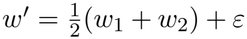, where 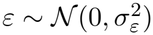 is the non-inherited component of offspring wealth (the ‘shock’ of the economics literature), and *w*_1_ and *w*_2_ are the wealths of the parents. We set 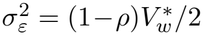, the equilibrium value for full inheritance of midparent wealth in the sorting model of [38]. Since midparent wealth has variance *λV*_*w*_, with *λ* = (1 + *ρ*)*/*2 (Appendix B), this keeps wealth variance at its initial value 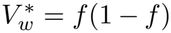 under neutrality in an infinite population. Ancestry and genotypes are transmitted as 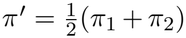 (infinite-genome limit) and 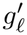 as the number of reference alleles among two transmitted alleles, one from each parent, which are the reference allele with probabilities *g*_1*ℓ*_*/*2 and *g*_2*ℓ*_*/*2 given the parents’ genotypes *g*_1*ℓ*_, *g*_2*ℓ*_, independently across offspring and loci.

#### Mating and reproduction

Each generation the population splits at random into two equal pools, each sorted by wealth. A random subset of round(*ρN/*2) of the *N/*2 rank positions is drawn. At each of these positions the two individuals of that wealth rank, one from each pool, are paired, and the individuals at the remaining positions are paired at random across the pools. This gives a wealth correlation between mates of *ρ* in an infinite population (slightly less than *ρ* in a finite population; Appendix C). Every individual is in exactly one pair. The *N/*2 pairs produce the *N* offspring of the next generation. For *s* = 0 the offspring numbers *n*_*j*_ are exchangeable with ∑_*j*_ *n*_*j*_ = *N*, mean 2 and variance *V*_*n*_, so that *N*_*e*_ = 4*N/*(2 + *V*_*n*_) (Section 2.1). In simulations the *n*_*j*_ are multinomial with total *N* and probabilities 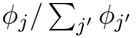 where the fertility weight of pair *j* is 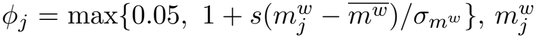 is the pair’s midparent wealth, and 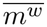 and 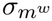 are the mean and standard deviation of 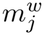 across pairs. With *s* = 0, all *ϕ*_*j*_ = 1 and we obtain *V*_*n*_ = 2(1 − 2*/N*) ≈ 2, which is the value for the diploid Wright–Fisher model. For the simulations with *V*_*n*_ *>* 2 in Appendix C the probabilities are first drawn from a symmetric Dirichlet distribution whose parameters are chosen to give the required *V*_*n*_ (Dirichlet-multinomial counts). For *s >* 0 we leave 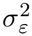 unchanged, so wealth variance is at 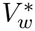 in an infinite population only in models with equal expected reproduction.

#### Repeated invasions

In the repeated-colonization model, initial wealth is Gaussian with variance 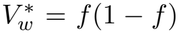. The results do not depend on this value, because pairing is by rank, colonists are placed relative to the current standard deviation, and all reported quantities are correlations. In the simulations, the genome consists of *L* unlinked loci with ancestral resident allele frequencies 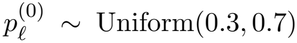. The colonists of different waves are assumed to originate from different source populations, where individuals from wave *k* have allele frequencies 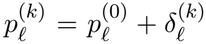 at every locus, with the sign of 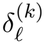 drawn independently for each locus and wave, and 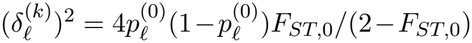, so that each source differs from the ancestral residents by *F*_*ST*,0_ on average over loci. Every *T* generations, *f N* individuals chosen uniformly at random are removed and replaced by *f N* colonists with wealth 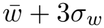 (current mean and standard deviation of *w*). The colonists have genotypes at all *L* loci drawn from 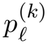, and ancestry *π*^(*k*)^ = 1 and 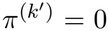 for all other waves *k*^*′*^ ≠ *k*. The fraction *π*^(*k*)^ of an individual’s genome originating from wave *k* is transmitted as the midparent value.

### B Moment dynamics and marker-level quantities

Let *λ* = (1 + *ρ*)*/*2. The rank-matched subset is chosen independently of wealth, so a fraction *ρ* of pairs consists of mates of (nearly) equal wealth and the remainder are paired at random. Thus Cov(*w*_1_, *w*_2_) = *ρV*_*w*_ (exact in the infinite-population limit; for finite *N* see Appendix C). Because matching is on wealth alone, Cov(*w*_1_, *π*_2_) = *ρc*_*t*_. Similarly, by the law of total covariance, Cov(*π*_1_, *π*_2_) = *ρ* Var(E[*π*|*w*]), the classical induced correlation between mates [60, 61], see also [62]. The ancestries of the matched mates are independent conditional on their common wealth rank, while randomly paired mates are fully independent.

Write 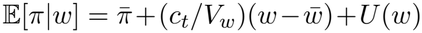, where the first two terms are the linear projection of *π* on *w* and the remainder *U* (*w*) is uncorrelated with *w*. Then 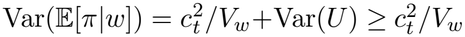, with equality when E[*π*|*w*] is linear, which it is exactly at *t* = 0, when wealth is binary, and approximately when (*w, π*) is close to jointly Gaussian. We use the linear value, and approximate 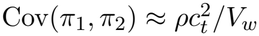. This approximation enters only the recursion for *V*_*π*_, while the covariance recursion *c*_*t*+1_ = *λc*_*t*_ is exact. Because Var(*U*) ≥ 0, the resulting *V*_*π,t*_ is a lower bound on the true ancestry variance, so Corr(*w, π*) and 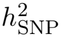, both of which have *V*_*π*_ in the denominator, are upper bounds, and the equilibrium correlation is at most *r*_*∗*_. In simulations with *ρ* = 0.95, *F*_*ST*,0_ = 0.01, *L* = 500, and *N* = 20,000 (below) the difference is small. The simulated 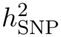 is 2–3% below Eq. (9) at *t* = 25–50.

Using this linearization, the midparent moments (*m*^*x*^ = (*x*_1_ + *x*_2_)*/*2 for *x* = *w, π*) are then Var(*m*^*w*^) = *λV*_*w*_, 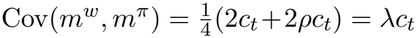 and 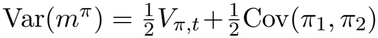. Since *w*^*′*^ = *m*^*w*^ + *ε* and *π*^*′*^ = *m*^*π*^ exactly (we assume no segregation variance in the infinite-genome limit), and offspring numbers do not depend on *w* or *π* (*s* = 0), the recursions

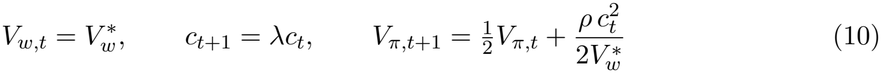

follow directly. The first two recursions are exact. The third is exact for the first generation step, from *t* = 0 to *t* = 1, while wealth is still binary, and holds in later generations under the linear approximation for E[*π* | *w*].

With 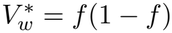 and *c*_*t*_ = *f* (1 − *f*)*λ*^*t*^, solving the linear recursion for *V*_*π,t*_ gives

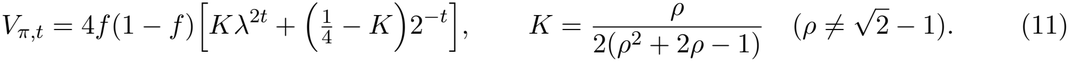

#### Result 1: correlation between wealth and ancestry

From Eq. (11) it follows that, under the linear approximation, 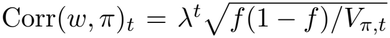 tends to 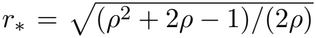 for 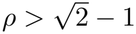 and → 0 otherwise.

The recursion for *V*_*π*_ can also be obtained from classical admixture theory using the recursion *V*_*π,t*+1_ = *V*_*π,t*_(1 + *P*_*t*_)*/*2, where *P*_*t*_ is the correlation between the ancestries of mates [33, 34]. Under random mating *P*_*t*_ = 0, and the recursion reduces to that of [73, Eq. 25]. In our model, assortment on wealth induces the ancestry correlation 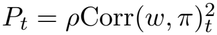 [60, 62]. For Corr(*w, π*) to reach an equilibrium *r*_*∗*_ while *c*_*t*_ decays by the factor *λ, V*_*π*_ must decay by *λ*^2^, which requires 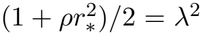. This gives 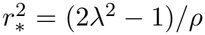, which is positive only if *λ*^2^ *>* 1*/*2. In economic models of group inequality a similar threshold appears, in the segregation of social networks, above which group differences persist [132].

#### Result 2: correlation between wealth and a single marker

The correlation *R*_*t*_ between wealth and the genotype at a single marker starts at 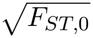, decays by the factor *λ* per generation, and is the same at every locus (Eq. (12)). To show this, let *o* ∈ {0, 1} indicate that a gene copy descends from a colonist founder. The copy is then a reference allele with probability *p*_*A,ℓ*_ + *δ*_*ℓ*_*o*. Let *ō* be the mean of *o* of the two gene copies of an individual, so that E[*g*_*ℓ*_ | *ō*] = 2*p*_*A,ℓ*_ + 2*δ*_*ℓ*_*ō*. Each parent transmits one of its two copies at random, so an offspring’s *ō* equals the mean of its parents’ *ō* plus segregation noise with mean zero that is independent of wealth. This is the recursion for *π* with added noise that does not covary with wealth, and *ō* = *π* in founders, so Cov(*w, ō*)_*t*_ = *c*_*t*_ and Cov(*w, g*_*ℓ*_)_*t*_ = 2*δ*_*ℓ*_*c*_*t*_. The two alleles of an offspring come from different parents and covary only through the parents’ origins, so for *t* ≥ 1, with *p*_*ℓ*_ = (1 − *f*)*p*_*A,ℓ*_ + *fp*_*B,ℓ*_ the population allele frequency and *q*_*ℓ*_ = 1 − *p*_*ℓ*_, 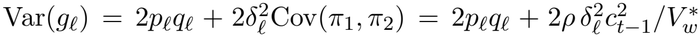. At *t* = 0 the two founder groups add the between-group term, 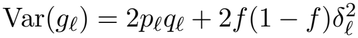, so that 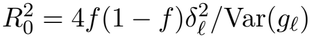. Substituting *c*_*t*_ = *f* (1 − *f*)*λ*^*t*^ and 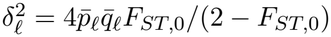 gives

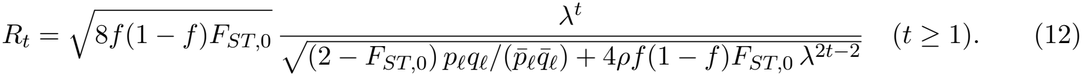

This result is exact for *ρ* = 0 and holds under the linear approximation for E[*π* | *w*] otherwise. For an equal merger (*f* = 1*/*2), 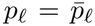, so 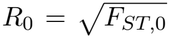 and *R*_*t*_ is identical at all loci. For other *f, p*_*ℓ*_*q*_*ℓ*_ differs from 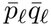 by a term of order *δ*_*ℓ*_, so *R*_*t*_ varies slightly among loci. For small *F*_*ST*,0_, 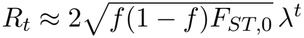.

#### Result 3: association statistic at a marker

The one-degree-of-freedom association statistic at sample size *n*, 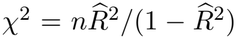 for the sample correlation 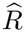, is approximately (large *n*) noncentral 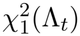 with 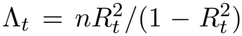, so E[*χ*^2^] ≈ 1 + Λ_*t*_ [59]. The allele-frequency dependence cancels because *F*_*ST*,0_ is assumed to be the same at all markers (Section 2.1). If instead the frequency difference *δ*_*ℓ*_ were held fixed across loci, loci with rarer alleles would show stronger associations.

#### Result 4: SNP heritability and polygenic score

The genotype covariance matrix is diag(*D*_*ℓ*_)+4*V*_*π,t*_*δδ*^*⊤*^, with *D*_*ℓ*_ = E[Var(*g*_*ℓ*_ | *π*)], and Cov(*w, g*_*ℓ*_) = 2*δ*_*ℓ*_*c*_*t*_, so the best linear genomic predictor of *w* has coefficients proportional to *δ*_*ℓ*_*/D*_*ℓ*_. With 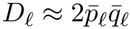 (below), these are proportional to the weights 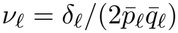 of the ancestry estimator. Since E[*g*_*ℓ*_ −2*p*_*ℓ*_ | *π*] = 2*δ*_*ℓ*_(*π* − *f*), the inverse-variance-weighted estimator is 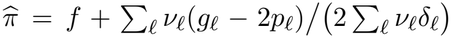 with weights 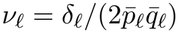. Treating alleles as independent given 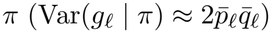 and ignoring drift, its error variance is the inverse of the Fisher information on an admixture proportion, 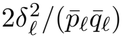 per marker [65], summed over markers: 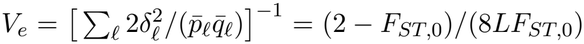. The second equality uses 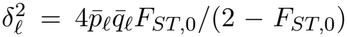, so every marker contributes the same information whatever its allele frequency. The error is uncorrelated with *π* and *w*, so 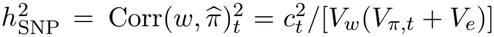, which is Eq. (9) for *f* = 1*/*2. Our simulations use weights *δ*_*ℓ*_ instead of *ν*_*ℓ*_. Using these weights multiplies *V*_*e*_ by 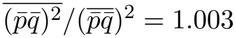 for 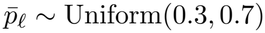.

With Mendelian transmission, 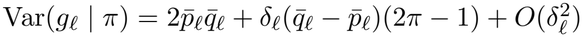. The linear term averages to zero for *f* = 1*/*2, so the error variance changes only at relative order *F*_*ST*,0_. Simulations at *ρ* = 0.95, *F*_*ST*,0_ = 0.01, *L* = 500 and *N* = 20,000 (30 replicates) agree with Eq. (9) to within 3% for *t* ≤ 75 and lie 14 ± 6% (mean ± standard error) above it at *t* = 100. Fig. 5 shows one of these simulations. These comparisons cover the period in which 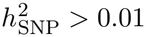. Afterwards, drift holds the simulated value near E[*R*^2^]_*∞*_ ≈ 10^*−*3^ (Eq. (2); Fig. 5). To leading order, E[*R*^2^]_*∞*_ is also the expected squared correlation of *w* with any fixed weighted sum of unlinked markers, such as 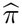. At *N* = 10^4^ (same *ρ* and *F*_*ST*,0_; *L* = 500 and 2,000, 10 replicates each), simulated 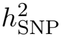 averaged over generations 250–400 is 0.0020, against E[*R*^2^]_*∞*_ = 0.0021.

In an infinite population, the apparent SNP heritability thus has a plateau at 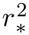 (for 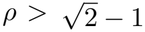) while *V*_*π,t*_ ≫ *V*_*e*_, then collapses as 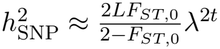. The plateau ends when *V*_*π,t*_ falls to *V*_*e*_, at generation *t*_c_ = ln(*K/V*_*e*_)*/*(2 ln(1*/λ*)) (≈ 92, 138, 183 generations for *L* = 10^4^, 10^5^, 10^6^ at *ρ* = 0.95, and 23, 34, 45 generations at *ρ* = 0.8, *F*_*ST*,0_ = 0.01).

Simulations of Results 2 and 4 are shown in Figs. 2, 6 (including variation of *F*_*ST*,0_) and 5 (right). Result 1 is tested indirectly by the simulation in Fig. 5 (right), because it enters Eq. (9) through *V*_*π,t*_.

**Figure 6:**
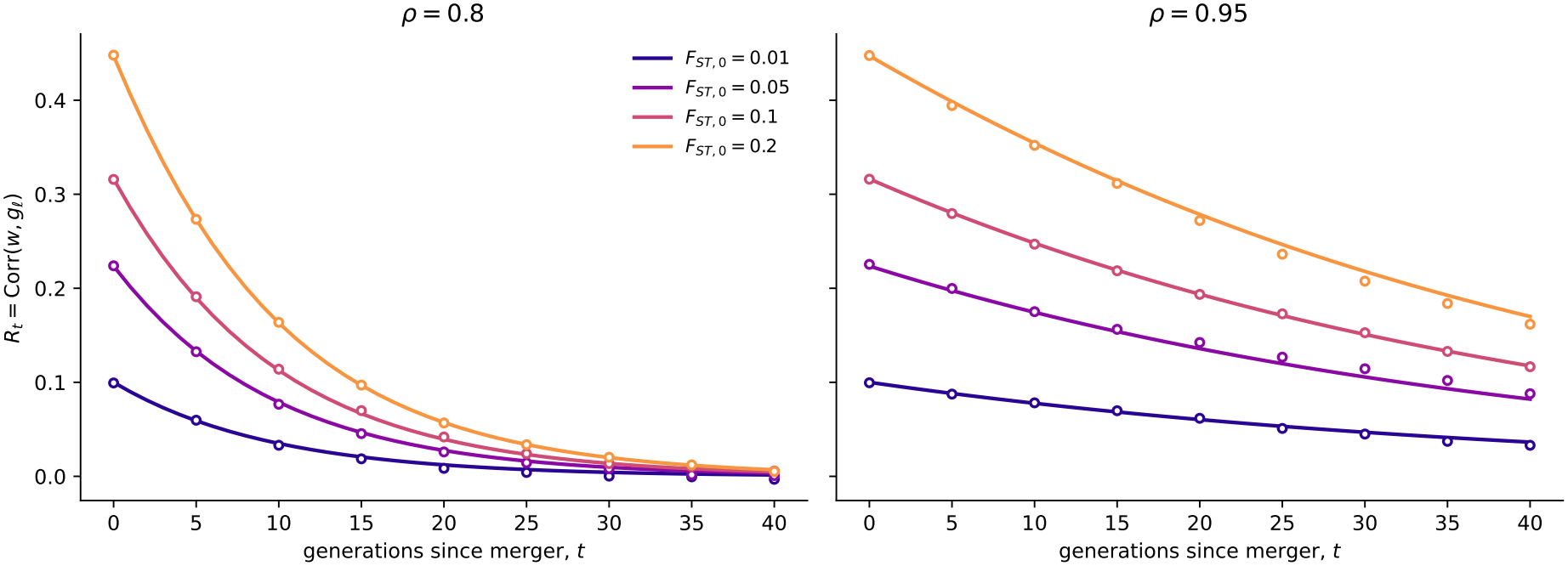
Sign-oriented wealth–genotype correlation *R*_*t*_ (Eq. (12)) after an equal merger for four values of *F*_*ST*,0_ at *ρ* = 0.8 (left) and *ρ* = 0.95 (right). Lines: Eq. (12), circles: mean over the 100 loci of one simulation with Mendelian transmission (*N* = 20,000, *V*_*n*_ = 2; signs oriented by *δ*_*ℓ*_). *F*_*ST*,0_ sets the intercept but not the decay factor.

### C The mixing–drift equilibrium

The solutions of Appendix B pertain to populations of infinite size. However, for populations of finite size, genetic drift will act to increase the correlation. In the following section we will explore this dynamic.

In a finite population let 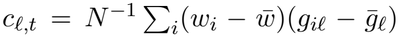 be the realized covariance between wealth and marker *ℓ* among the *N* individuals of generation *t, V*_*g*_ = Var(*g*_*ℓ*_), and 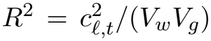 the realized squared correlation (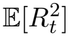 in the main text is its expectation; in an infinite population *c*_*ℓ,t*_ = 2*δ*_*ℓ*_*c*_*t*_). Averaging over pairing, segregation, shocks and offspring numbers, E[*c*_*ℓ,t*+1_ | generation *t*] = *λc*_*ℓ,t*_ by the argument for *c*_*t*_ in Appendix B with *g*_*ℓ*_ in place of *π*, so 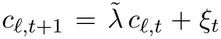 with E[*ξ*_*t*_ | generation *t*] = 0 and 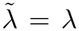 to leading order (see the finite-population correction below). Let *n*_*j*_ be the offspring number of pair *j* (exchangeable, ∑_*j*_ *n*_*j*_ = *N*, mean 2, variance *V*_*n*_, independent of wealth and genotype; *s* = 0). Write 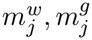 for the midparent wealth and genotype of pair *j*, and 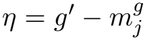 for the Mendelian deviation of an offspring’s genotype (E[*η*^2^] = *V*_*g*_*/*2 under Hardy–Weinberg proportions).

An offspring *i* of pair *j*(*i*) has 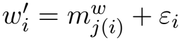 and 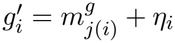, so, up to centering terms of order 1*/N*,

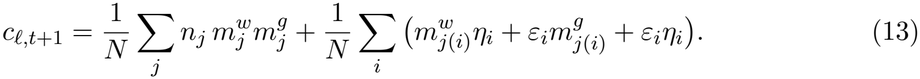

At equilibrium (*c* ≈ 0, so *w* and *g* are uncorrelated), the innovation variance has five leading-order sources. Their cross-covariances vanish to leading order because *ε* and *η* have mean zero and are independent of each other, of the pairs and of the *n*_*j*_, and *n*_*j*_ − 2 has mean zero given the pairs:

a. *pairing* : with *n*_*j*_ at its mean 2, the first term is *N*^*−*1^∑_*j*_ (*w*_1_ + *w*_2_)(*g*_1_ + *g*_2_)*/*2 = *c*_*ℓ,t*_*/*2 + *S/*(2*N*), where the own-terms sum to ∑_*i*_ *w*_*i*_*g*_*i*_ = *Nc*_*ℓ,t*_, which pairing does not change, and *S* = ∑ _*j*_ (*w*_1_*g*_2_ + *w*_2_*g*_1_) collects the cross-products. Each product 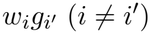 has variance *V*_*w*_*V*_*g*_ at equilibrium. Under rank matching *w*_1_ ≈ *w*_2_, so a rank-matched pair’s cross-products equal its own-terms, *w*_1_*g*_1_ + *w*_2_*g*_2_. Because the pools and the matched ranks are chosen at random, the matched individuals form a uniformly random set *M* of *ρN* individuals, and ∑ _*i∈M*_ *w*_*i*_*g*_*i*_ has the without-replacement sampling variance *ρ*(1 − *ρ*)*NV*_*w*_*V*_*g*_. The remaining (1 − *ρ*)*N/*2 pairs are a random one-to-one matching of the unmatched individuals of the two pools. The sum of their cross-products has variance equal to the number of pairs times 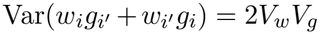, i.e., (1 − *ρ*)*NV*_*w*_*V*_*g*_, and a mean of order 1 [133]. The two parts are uncorrelated, so Var(*S*) = (1 − *ρ*^2^)*NV*_*w*_*V*_*g*_, which contributes (1 − *ρ*^2^)*V*_*w*_*V*_*g*_*/*(4*N*) to Var(*ξ*_*t*_). In a finite population, rank-matched mates have wealth correlation *κ* slightly below one (finite-population correction, below), and the approximation *w*_1_ = *w*_2_ changes this contribution only at relative order 1 − *κ* ≈ (6–8)*/N* (*N* = 10^3^–10^4^).
b. *Mendelian segregation against midparent wealth*: Var(*m*^*w*^) E[*η*^2^]*/N* = *λV*_*w*_*V*_*g*_*/*(2*N*).
c. *wealth shocks against midparent genotype*: 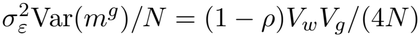.
d. *shock–segregation products*: 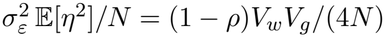.
e. *variation in offspring number* : the term 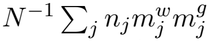 varies with the *n*_*j*_. For exchangeable counts with fixed total, its variance is *V*_*n*_Var(*m*^*w*^)Var(*m*^*g*^)*/*(2*N*) = *V*_*n*_*λV*_*w*_*V*_*g*_*/*(4*N*).

Terms (a)–(d) do not depend on *V*_*n*_: (b)–(d) are sums over the *N* offspring, and (a) involves only the mean of the *n*_*j*_. Summing, and using (1 − *ρ*^2^) + 2(1 − *ρ*) = 4(1 − *λ*^2^),

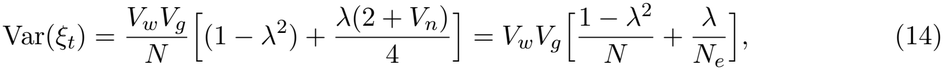

where *N*_*e*_ = 4*N/*(2 + *V*_*n*_). This is the usual effective size: the variance of the change in allele frequency per generation is *p*_*ℓ*_*q*_*ℓ*_*/*(4*N*) from segregation plus *V*_*n*_*p*_*ℓ*_*q*_*ℓ*_*/*(8*N*) from variation in offspring number, in total *p*_*ℓ*_*q*_*ℓ*_*/*(2*N*_*e*_), with *p*_*ℓ*_ the current allele frequency. This is Wright’s formula with each parent’s offspring-number variance equal to *V*_*n*_ [30, 31]. Sources (b) and (e) are these same two sampling processes, so together they give *λ/N*_*e*_. Sources (a), (c) and (d) involve pairing or the non-inherited component of wealth. They do not depend on *V*_*n*_ and scale with 1*/N*.

Treating *V*_*w*_, *V*_*g*_, and hence Var(*ξ*_*t*_) as constant on the mixing timescale, the AR(1) recursion gives 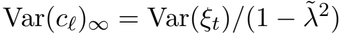. Since E[*c*_*ℓ*_] = 0 at equilibrium, E[*R*^2^]_*∞*_ ≈ Var(*c*_*ℓ*_)_*∞*_*/*(*V*_*w*_*V*_*g*_). Setting 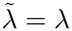 gives Eq. (2). Because Var(*ξ*_*t*_) depends on *c*_*ℓ,t*_ only at relative order *R*^2^, the founder signal and the drift contribution add to leading order, giving 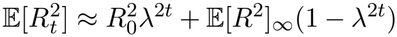.

The same equilibrium value follows heuristically by summing over relatives (cf. cryptic relatedness [42]). At the equilibrium there is no founder association. Because genotype has no effect on wealth and wealth shocks are independent of segregation, wealth and genotypes are then independent given the pedigree, so 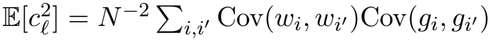, with covariances over realizations given the pedigree. Hence 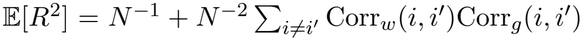, where Corr_*w*_(*i, i*^*′*^) is the correlation of *w*_*i*_ and 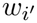 across realizations given the pedigree and Corr_*g*_(*i, i*^*′*^) is the coefficient of relationship. The *i* = *i*^*′*^ terms give the chance correlation 1*/N*. Two random individuals are full siblings with probability (*N/*2)E[*n*_*j*_(*n*_*j*_ − 1)]*/N* ^2^ = (2 + *V*_*n*_)*/*(2*N*) = 2*/N*_*e*_, with Corr_*w*_ = *λ* and Corr_*g*_ = 1*/*2. Each further degree of cousinship multiplies the wealth correlation by *λ*^2^ (one factor *λ* per generation of descent on each side; e.g., the midparents of first cousins covary by 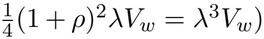, the genotype correlation by 1*/*4, and the number of such relatives by 4. Summing gives *λ/*(*N*_*e*_(1 − *λ*^2^)). This count treats each line of descent separately. Pairs related through several lines add cross-products that it omits. Under strong assortment the sum extends over about 1*/*(1 − *λ*^2^) generations (20 at *ρ* = 0.95). This is beyond the ≈ log_4_(*N*_*e*_*/*2) generations after which two random individuals expect to share at least one line of descent of that depth (the expected number for *d*-th cousins is 2·4^*d*^*/N*_*e*_; Appendix H). The omitted terms are therefore not negligible a priori, and the argument is heuristic. The stochastic recursion above does not rely on this heuristic, and simulations agree with the recursion’s result (below).

#### Wright–Fisher mating

This result is specific to monogamous pairs, in which all offspring of a pair are full siblings. In a classical diploid Wright–Fisher population each offspring draws its two parents independently from generation *t*. Assortment can then be defined per offspring by drawing the second parent so that the two parents’ wealths have correlation *ρ*, with E[*w*_2_ | *w*_1_] = *ρ w*_1_ and each parent chosen uniformly at random marginally. The decay factor is still 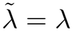, but given generation *t* the offspring are now independent and identically distributed, so Var(*ξ*_*t*_) = Var(*w*^*′*^*g*^*′*^)*/N* = *V*_*w*_*V*_*g*_*/N* to leading order. Sources (b)–(d) are unchanged, the pairing source (a) vanishes because the partner is redrawn for each offspring, and the offspring-number source equals (e) with *V*_*n*_ = 2. Hence E[*R*^2^]_*∞*_ = 1*/*(*N* (1 − *λ*^2^)) = 1*/N* + *λ*^2^*/*(*N* (1 − *λ*^2^)). In terms of relatives, with *V*_*n*_ = 2 both mating systems have *N*_*e*_ = *N*, but full siblings (monogamy) have wealth correlation *λ*, and half siblings (Wright–Fisher) *λ*^2^. The difference from Eq. (2), *λ/*(*N* (1 + *λ*)), is at most 1*/*(2*N*) and becomes negligible relative to the equilibrium under strong assortment.

#### Finite-population correction

In a finite population, rank-matched mates are not perfectly correlated in wealth: with 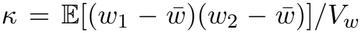 over rank-matched pairs, *κ <* 1: in 800 simulated random splits (*N* = 10^3^, 2 × 10^3^ and 10^4^, with Gaussian wealth and with the model’s equilibrium wealth at *ρ* = 0.9), *N* (1 − *κ*) ≈ 6–8. Then 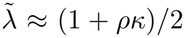. For example, 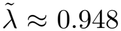 at *ρ* = 0.9 and *N* = 2,000, against *λ* = 0.95. The fitted autoregressive coefficient of the per-locus covariance in simulation is also 0.948 (*L* = 200, 3,000 generations, 8 replicates). Because 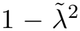 is small under strong assortment, this correction lowers the equilibrium. At *N* = 2,000 the corrected *N* E[*R*^2^]_∞_ is 10.4–10.5 at *ρ* = 0.9 and 19.3–19.7 at *ρ* = 0.95, against 10.31 and 19.34 simulated (below). At *N* = 10^4^ the correction lowers the equilibrium by less than 1% at *ρ* = 0.9 and by 1–1.5% at *ρ* = 0.95.

##### Simulations

The equilibrium simulations start without founder differentiation (no colonist group), with *p*_*l*_ ∼ Uniform(0.3, 0.7) at *L* = 200 markers and initial wealth 0 or 1 with probability 1*/*2 each. After a burn-in of 30 + 8*/*(1 − *λ*^2^) generations, E[*R*^2^] is averaged over 300 generations (*N* = 2,000; at *N* = 10^4^, one replicate with *L* = 64 and 60 generations). With *V*_*n*_ = 2 (*N*_*e*_ = *N*), simulated *N* E[*R*^2^]_∞_ is 1.66, 2.67, 5.60, 10.31, 19.34 at *ρ* = 0, 0.5, 0.8, 0.9, 0.95 (*N* = 2,000; four replicates), against 1.67, 2.71, 5.74, 10.74, 20.75 from Eq. (2). At *N* = 10^4^ the values are 1.69 and 10.63 at *ρ* = 0 and 0.9 (against 1.67 and 10.74; Fig. 1).

With Dirichlet-multinomial offspring numbers (*N* = 2,000, eight replicates; same setup, burn-in 50 and 150 and averaging over 400 and 600 generations at *ρ* = 0.5 and 0.9), simulated *N* E[*R*^2^]_∞_ is 3.54 and 4.41 at *ρ* = 0.5 for *V*_*n*_ = 4 and 6 (against 3.57 and 4.43) and 15.4 and 19.8 at *ρ* = 0.9 (against 15.6 and 20.5). The effective sizes estimated from the decay of heterozygosity (*N* = 2,000, *L* = 1,000 markers, 2,000 generations, 10 replicates per setting) agree with 4*N/*(2 + *V*_*n*_) to within 2% at *ρ* = 0 (*V*_*n*_ = 2, 4, 6) and at *ρ* = 0.9 for *V*_*n*_ = 2, 4, and are 3.5% lower at *ρ* = 0.9, *V*_*n*_ = 6.

Because fixation and loss of alleles occur on the much longer timescale *O*(*N*_*e*_), the equilibrium persists until alleles are lost or fixed, and we found no trend in the simulated equilibrium value over 1,200 generations (*ρ* = 0.9, *N* = 2,000, *L* = 200, 16 replicates; *N* E[*R*^2^] = 10.43 ± 0.09 over generations 101–1,300, slope −0.08 ± 0.18 per 1,000 generations).

##### Association statistics

Loci are exchangeable, so the same value gives the expected uniform inflation of association statistics. For a random sample of *n* ≤ *N* individuals the sampling variance of the sample covariance is (*V*_*w*_*V*_*g*_*/n*)(1 − *n/N*), so, with 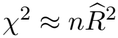, E[*χ*^2^] ≈ 1 − *n/N* + *n* E[*R*^2^]_∞_, and the chance term 1*/N* cancels, giving Eq. (8). In simulation (*ρ* = 0.9, *N* = 2,000, *n* = 1,000, *V*_*n*_ = 2, four replicates) E[*χ*^2^] = 5.73 ± 0.13, against 5.87.

### D Wealth-dependent fertility

In this section we explore models with correlation between wealth and reproductive success (elite over-reproduction). We now assume that the number of offspring of pair *j* is proportional to the fertility weight 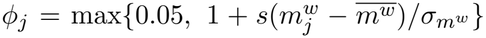, which increases linearly with the pair’s standardized midparent wealth 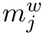 at a rate set by the fertility gradient *s* ≥ 0. With pair fitness linear in standardized midparent wealth, and ignoring the lower bound 0.05 on *ϕ*_*j*_, E[*ϕ*_*j*_] = 1. The selection differential on any pair-level variable *m*^*x*^ (the change in its mean caused by unequal fertility) is 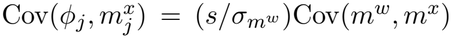, with covariances across pairs and 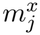 the midparent value of *x* in pair *j*. Taking *x* = *π* and using 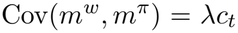 and 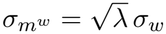 gives Eq. (3), the Price equation [50, Eq. 1] (Robertson’s secondary theorem [49]) applied to ancestry, whose fitness correlate is culturally transmitted.

#### Effective population size

With *s >* 0, offspring number is correlated with midparent wealth. Because wealth is inherited, a pair’s fertility advantage recurs in its descendants, so its long-term genetic contribution varies more than its offspring number, and *N*_*e*_ falls below its value at *s* = 0 [53, 54, 55, 56, 57, 58]. In the simulations of Fig. 3 (*N* = 10^4^), *N*_*e*_ is estimated from the decay of heterozygosity over generations 150–400. With *λ* = 0.95, Eq. (2) evaluated at these estimates gives *N* E[*R*^2^] = 13.8, about 370 and about 1,000 at *s* = 0.02, 0.05 and 0.1, against 13.9, 97 and 97 simulated (generations 250–400). Eq. (2) thus holds at *s* = 0.02 but overstates the association at *s* = 0.05 and 0.1, where a few wealthy lineages dominate reproduction. A possible reason is that *N*_*e*_ reflects coalescence over many generations, whereas the association reflects relatedness within the last ∼ 1*/*(1 − *λ*^2^) generations.

#### Stochastic rank matching

The population again splits at random into two pools. Within each pool every individual is scored by the normal score of their wealth rank plus independent Gaussian noise of variance 1*/ρ*−1, and individuals of equal score rank in the two pools are paired. The normal scores of mates’ wealth ranks then have correlation *ρ*, as in bivariate-normal models of assortment, and for Gaussian wealth the expected partner is the same as under rank matching. Unlike rank matching, however, stochastic rank matching guarantees no one a partner of equal rank. At *ρ* = 0.9, the partner of an individual in the top 1% of wealth is also in the top 1% with probability 0.53, against 0.83 under rank matching (simulated pairings of *N* = 10^4^ individuals). Without selection, the two rules gave the same mixing–drift equilibrium in the simulations of Fig. 3 (*ρ* = 0.9; *N* E[*R*^2^] = 10.70 ± 0.11 and 10.71 ± 0.10, mean ± standard error, generations 250–400; Eq. (2): 10.74). With selection, stochastic rank matching gave *N* E[*R*^2^] = 11.2, 13.2 and 18.2 and *N*_*e*_ ≈ 9,600, 4,300 and 1,400 at *s* = 0.02, 0.05 and 0.1 (Fig. 3D), against 11.2, 24 and 71 from Eq. (2), so Eq. (2) also overstates the association under this rule when *s* ≥ 0.05.

### E Repeated invasions

With invasions every *T* generations from independent source populations (Appendix A), the expected genotype at locus *l*, conditional on ancestry fractions *π*^(*k*)^ from waves *k* = 1, 2, …, is 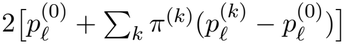, so 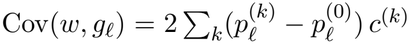, where 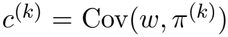. Because the signs of 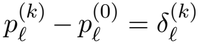 are independent across waves and loci, cross terms vanish in expectation over loci. Using 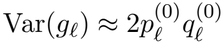 (up to terms of order *F*_*ST*,0_),

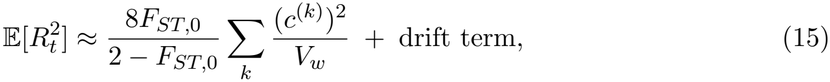

where the expectation is over loci and the drift term is the mixing–drift contribution of Appendix C. Each wave contributes its own term.

Between invasions *c*^(*k*)^ decays by *λ* per generation, the mean ancestry 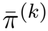 is constant, and 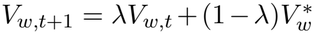. At an invasion, a random fraction *f* of the population is replaced by colonists at 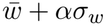 (*α* = 3 in our simulations) with *π*^(*k*)^ = 1 for the new wave *k* and 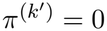 for all earlier waves *k*^′^. Mixing a fraction 1 − *f* of the previous population with this point mass, and writing *c*, 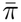, *V*_*w*_ and *σ*_*w*_ for the values just before the invasion, gives

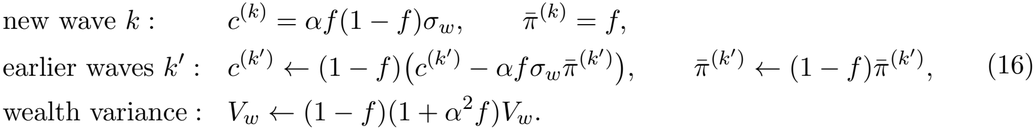

For the new wave, Corr(*w, π*^(*k*)^)^2^ = *α*^2^*f/*(1+*α*^2^*f*) (= 9*f/*(1+9*f*) at *α* = 3) and Corr(*π*^(*k*)^, *g*_*l*_)^2^ ≈ 4*f* (1 − *f*)*F*_*ST*,0_, so 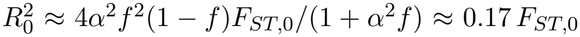 at *f* = 0.1, *α* = 3. For an equal merger 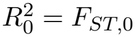. The new wave’s term then decays as 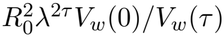, *τ* generations after the invasion: somewhat more slowly than *λ*^2*τ*^ while the inflated wealth variance relaxes.

For an earlier wave, each invasion multiplies the covariance with wealth by 1 − *f* and reduces it by 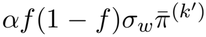. Let 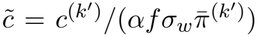, with 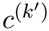 and 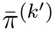 evaluated just after an invasion. At constant *σ*_*w*_, each later invasion maps 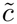 to 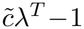, starting from 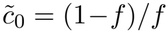. The association along an older axis therefore reverses sign at the first later invasion if (1 − *f*)*λ*^*T*^ *< f*, and at a later one otherwise. Between invasions it decays at rate *λ*. Ignoring the older axes and the variance relaxation, the newest term alone is 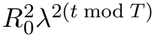. If the drift component is treated as restarting at each invasion, it builds up as E[*R*^2^]_∞_(1 − *λ*^2(*t* mod *T*)^), and averaging over a cycle gives Eq. (4).

Iterating Eqs. (15) and (16) to a periodic equilibrium gives the exact cycle averages of Fig. 4 (right). For *f* = 0.1, *α* = 3, *ρ* = 0.8–0.95 and *T* = 5–15, in an infinite population the most recent wave alone retains 5–23% more than Eq. (4) with E[*R*^2^]_∞_ = 0, and all waves together 27–61% more. In simulations (Fig. 4, left; four further replicates), the recursion matches the simulated mean *R*^2^ over loci to within 8% at every time point checked, and it also reproduces each wave’s covariance with wealth, including the sign reversals. With the variance relaxation included, *T*_∗_ is obtained numerically. It is somewhat larger than the expression in Section 2.5: 28.6 generations for the elite of that section, against 24.8 from the expression. The two coincide for an equal merger.

### F Sex-biased colonization: X versus autosomes

Here, unlike elsewhere, the sexes are modeled explicitly and occur in equal numbers. Each pair contains one female and one male. Assortment and wealth transmission are sex-independent, and offspring sex is random. Let *u*_*t*_ = Cov(*w, π*_*X*_)_*t*_ among females and *v*_*t*_ = Cov(*w, π*_*X*_)_*t*_ among males, where *π*_*X*_ denotes an individual’s X-chromosomal colonist ancestry (the mean over a female’s two copies; a male’s single copy). A son’s X comes from his mother 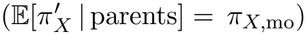. A daughter receives one maternal draw and the paternal X 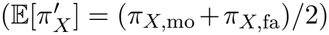. With offspring wealth *w*^′^ = (*w*_mo_ + *w*_fa_)*/*2 + *ε* and wealth correlation *ρ* between mates (so that Cov(*w*_fa_, *π*_*X*,mo_) = *ρ u*_*t*_ and Cov(*w*_mo_, *π*_*X*,fa_) = *ρ v*_*t*_),

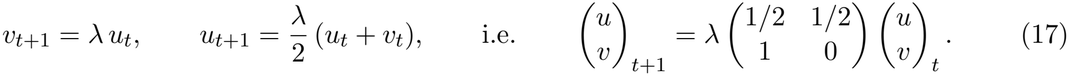

The relations between mates require equal wealth distributions in the two sexes, which hold from *t* = 1 on. At *t* = 0, with a single-sex elite whose mates all have the same wealth, the first step is instead (*u*_1_, *v*_1_) = (*v*_0_*/*4, 0) for a male elite and (*u*_0_*/*4, *u*_0_*/*2) for a female elite, and the recursion above applies from *t* = 1. The 2 × 2 matrix in this recursion, which also governs X-chromosomal admixture fractions [80], has eigenvalues 1 and −1*/*2, so the full recursion has eigenvalues *λ* and −*λ/*2. The X-linked covariances therefore decay asymptotically at the autosomal rate *λ*, with a damped alternating transient of ratio −*λ/*2. This transient is the covariance analogue of the oscillatory approach of X-chromosomal admixture fractions to their equilibrium [80].

The asymptotic amplitude is the projection of the *t* = 1 values on the left eigenvector (2*/*3, 1*/*3), i.e., 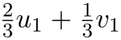. This is the classical weighting of female and male X chromosomes [50, Eq. 5], [80, Eq. 14]. For autosomes, let 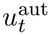 and 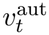 be the covariances Cov(*w, π*) with autosomal ancestry *π* among females and among males. The matrix then has both rows equal to (1*/*2, 1*/*2), with eigenvalues 1 and 0 and projection 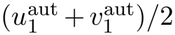. At *t* = 1, 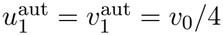 for a male elite and *u*_0_*/*4 for a female elite.

For a purely male colonist elite (*u*_0_ = 0, and *v*_0_ the same for X and autosomes, since a colonist male’s X and autosomal ancestries are both 1), the equilibrium X:autosome ratio of the wealth–ancestry covariance is therefore 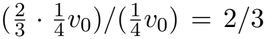. For a purely female elite it is 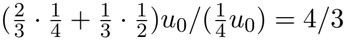. For a sex-balanced merger it is 1.

Marker-level covariances in females inherit these ratios through Cov(*w, g*_*l*_) = 2*δ*_*l*_ Cov(*w, π*_*X*_) at X-linked and 2*δ*_*l*_Cov(*w, π*) at autosomal markers. In males, whose X genotype has a single copy, Cov(*w, g*_*l*_) = *δ*_*l*_ Cov(*w, π*_*X*_), so in males the X:autosome ratio of marker covariances is half the ancestry ratio.

### G Ancestry-dependent wealth shocks (discrimination)

Let the offspring wealth rule be 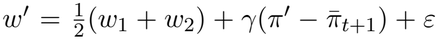, with 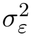 readjusted each generation to hold *V*_*w*_ at 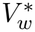. Then 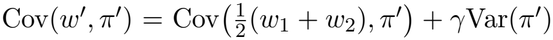, i.e., 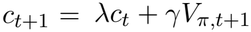, Eq. (5), with solution 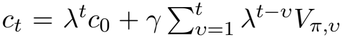. If ancestry variance is held at 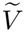 (e.g., by population structure), the covariance equilibrates at 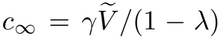. Since 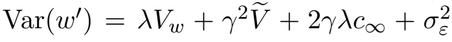, an equilibrium *V*_*w*_ with 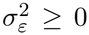 requires 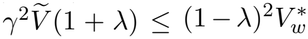. The corresponding per-locus association follows by Cov(*w, g*_*l*_) = 2*δ*_*l*_*c*. For a market return to a visible trait *z* correlated with ancestry, the same algebra holds for the ancestry-borne component with *γ* replaced by *γ*Cov(*z, π*)*/V*_*π*_, and the equilibrium component then lies at the trait loci (below).

#### Trait-targeted discrimination and its genomic architecture

Let the discriminated trait be genetically determined, 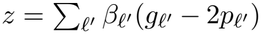, where 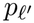 is the current population frequency of the reference allele at locus *l*^′^ and 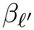 its effect on *z*, with the shock component 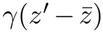 (and 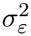 reduced accordingly to hold *V*_*w*_ at equilibrium). For any locus *l*, with *c*_*l,t*_ = Cov(*w, g*_*l*_)_*t*_,

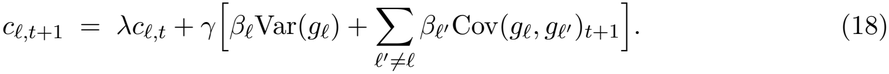

At a causal locus, Var(*g*_*l*_) ≈ 2*p*_*l*_*q*_*l*_, with *p*_*l*_ the current allele frequency and *q*_*l*_ = 1−*p*_*l*_. Unlike *V*_*π*_, which decays, this variance is maintained by Mendelian segregation and, in a finite population, lost only by drift at rate 1*/*(2*N*_*e*_) per generation. In an infinite population and to leading order in *γ*, neglecting the disequilibrium between loci discussed below, the covariance therefore equilibrates at *c*_*l*,∞_ = *γβ*_*l*_Var(*g*_*l*_)*/*(1−*λ*). The per-locus correlation is then 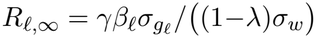, which differs from the mixing–drift equilibrium *R*_∞_. In the absence of linkage disequilibrium between causal loci, the causal loci jointly explain a proportion 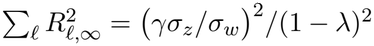 of wealth variance, where 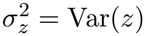. By the same variance argument, an equilibrium *V*_*w*_ with 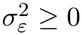 requires 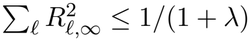.

Because wealth is correlated with *z*, assortative mating on wealth also generates disequilibrium between the causal loci each generation [61], as well as excess homozygosity at each causal locus. Both arise from the covariance between mates’ values of *z*, ≈ *ρ*Cov(*w, z*)^2^*/V*_*w*_, which is of relative order 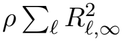. We neglect them, assuming that the causal loci explain a small share of wealth variance. A neutral locus (*β*_*l*_ = 0) unlinked to the causal loci retains only the ancestry-borne component decaying at *λ*. For illustration, with 10–100 major loci and linkage neighborhoods of 10^5^ bp [63], the equilibrium architecture occupies a fraction of order 3 × 10^−4^–3 × 10^−3^ of a 3.1 Gb genome. Although this model describes an entirely socially contingent contribution, it is formally causal and concentrated at the causal loci and at markers in linkage disequilibrium with them. Importantly, the predictions from this model will differ from a model of discrimination that assumes discrimination on descent itself, with *γ* acting on *π* or on a social classification correlated with *π*. Such models instead sustain the genome-wide association for as long as the classification persists and ancestry variance remains.

### H GWAS estimands under structure correction

In the infinite-population model without trait-targeted discrimination (Appendix G), exact adjustment for *π* removes every founder-axis single-marker association: after residualizing both *w* and *g*_*l*_ on *π*, their covariance is zero. This holds for any *s* and in every generation: wealth, mating and fertility do not depend on genotype, so each copy is of colonist origin with probability equal to its transmitting parent’s *π* (Appendix A), and E[*g*_*l*_ | *π, w*] = 2(*p*_*A,l*_ + *δ*_*l*_*π*). In a finite population this holds only in expectation given the pedigree, and the mixing–drift equilibrium, which is not aligned with *π*, remains.

Now let 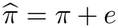, with estimation error *e* of variance *V*_*e*_, independent of *π, w* and *g*_*l*_. This holds when 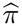 is computed without marker *l* (cf. [101, 104]), and approximately when *L* is large. Linear adjustment for 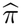 leaves residual covariance 2*δ*_*l*_*c*_*t*_(1 − *ω*_*t*_), where *ω*_*t*_ = *V*_*π,t*_*/*(*V*_*π,t*_ + *V*_*e*_). The residual wealth variance is 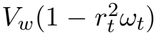, with *r*_*t*_ = Corr(*w, π*)_*t*_, so per-marker noncentralities are reduced by the factor 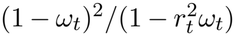, to relative order *F*_*ST*,0_. This matches the partial correlation controlling for an unreliably measured variable [95, Eq. 3]. See also [96]. Because 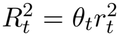 with *θ*_*t*_ ≈ *V*_*π,t*_*/*(*LV*_*e*_) (below), a founder association strong enough for genome-wide-significant hits 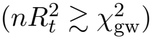 requires 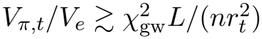, at least 60 at *L* = 10^6^, *n* = 5 × 10^5^.

Then *ω*_*t*_ is above 0.98, and the remaining fraction of the noncentrality is below 0.02. The founder axis enters the sample eigenstructure above the spiked-eigenvalue (Baik–Ben Arous–Péché) detection threshold, at marker-level differentiation 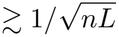 [91], whereas genome-wide significance of a single marker requires 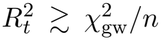. Since 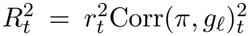, and 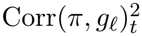 is the marker’s differentiation along the ancestry axis, *R*_*t*_^2^ never exceeds that differentiation. The ratio of the two thresholds, 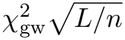, exceeds one whenever *L > n/*900 (with 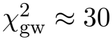). Hence, if all markers are equally differentiated (Appendix A), or more generally for any marker less than 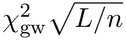-fold more differentiated than the genome average, founder-axis confounding strong enough to produce genome-wide-significant hits is also detectable by PCA. This concerns detection of the axis. How well the leading component then estimates *π* depends on the margin above the threshold, about 10-fold at *n* = 5 × 10^5^ and about 6 × 10^4^ independent markers.

#### Genome-wide estimates

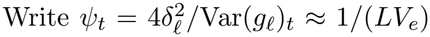 and *θ*_*t*_ = *ψ*_*t*_*V*_*π,t*_, the share of each marker’s variance due to ancestry 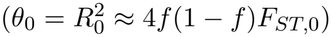, so that 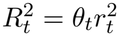 and any two unlinked markers have genotype correlation ±*θ*_*t*_. In an infinite population two random individuals are independent, so for standardized wealth *y* and the GRM 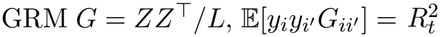 and 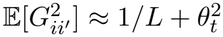, and the Haseman–Elston estimate 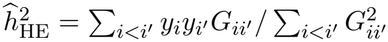 has expectation

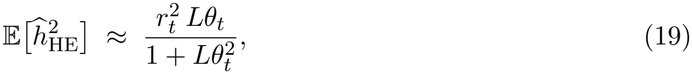

whereas Eq. (9) is 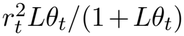. The two agree only when *Lθ*_*t*_ ≪ 1. Otherwise the Haseman–Elston estimate is larger, and exceeds one when 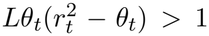, i.e., approximately when 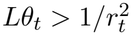.

For causal effects in admixed populations the corresponding term (directional linkage disequilibrium) appears in [70, Eq. A2] without a closed form. REML estimates are bounded by one, consistent with the large REML estimates for phenotypes that depend only on region (50–60% [98]) and for birthplace coordinates (up to 100% [67]).

Adjusting *y* for 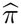 estimated from markers not in the GRM multiplies the founder part of the numerator by the same factor 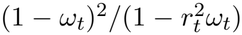 as the per-marker noncentralities. If 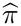 is computed from the GRM markers themselves, 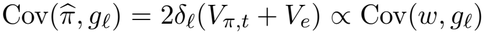, and approximately so for the leading PC. The adjusted wealth is then uncorrelated with every GRM marker, and the founder part vanishes (cf. the adjustment by the leading principal component of the full GRM in [68, Eq. A9]).

For a polygenic score 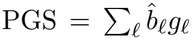 from a large GWAS, the marginal effects are *b*_*ℓ*_ = 2*δ*_*ℓ*_*c*_*t*_*/*Var(*g*_*ℓ*_). Because 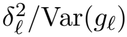 is the same at every marker, PGS is then proportional to the inverse-variance ancestry estimate, and its squared correlation with wealth in an independent sample is Eq. (9). Adjustment for 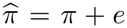, with *e* independent of the tested marker, gives *b*_*ℓ*_ ∝ *δ*_*ℓ*_(1 − *ω*_*t*_)*/*[Var 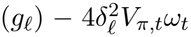]. This is again ∝ *δ*_*ℓ*_*/*Var(*g*_*ℓ*_), because 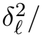 Var(*g*_*ℓ*_) is the same at every marker. The adjusted score is therefore proportional to the unadjusted one and explains the same variance, but its mean difference along the ancestry axis is multiplied by (1 − *ω*_*t*_)*/*(1 − *θ*_*t*_*ω*_*t*_) ≈ 1 − *ω*_*t*_, consistent with the simulations of [69]. A finite GWAS sample reduces this mean difference further, through the per-marker noncentrality, and a covariate computed from the scored markers themselves removes it.

In a finite population the numerator and denominator of the Haseman–Elston estimate gain the pedigree terms derived below, *λ*(1 − *λ*^2*t*^)*/*(*N*_*e*_(1 − *λ*^2^)) and 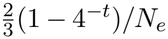, and the estimate tends to Eq. (20) once the founder part has decayed. In simulations at the mixing–drift equilibrium, adjustment for 10 PCs removed 78–96% of the pedigree term at *ρ* = 0.95, 5–76% at *ρ* = 0.8 and 4–33% at *ρ* = 0.5, depending on *N* and *n* (Table 1).

In individual-based simulations of an equal merger (*N* = 10^4^, *V*_*n*_ = 2, rank matching; *ρ* = 0.8 with *F*_*ST*,0_ = 0.05 and *ρ* = 0.95 with *F*_*ST*,0_ = 0.01 and 0.05; 1,000 GRM markers and 1,000 further markers for estimating ancestry; samples of *n* = 4,000 at *t* = 1–80; 4 replicates), the mean Haseman–Elston estimate over replicates was within 5% of Eq. (19) plus these pedigree terms, evaluated at the simulated *r*_*t*_ and *θ*_*t*_. Eq. (19) alone was within 6% for *t* ≤ 10 (up to *t* = 25 at *ρ* = 0.95, *F*_*ST*,0_ = 0.05) and too low thereafter. Maximum-likelihood estimates were 0.27–0.55 where the Haseman–Elston estimate was 0.45–13.9.

In simulations of polygenic scores (*N* = 10^4^; *ρ* = 0.8, *F*_*ST*,0_ = 0.05 and *ρ* = 0.95, *F*_*ST*,0_ = 0.01; 1,000 score markers and 100 or 200 further markers for estimating ancestry; training and test samples of 5,000, the test sample from the same or from a second population with the same founders; *t* = 2–40; 10 replicates), the squared correlations of adjusted and unadjusted polygenic scores with wealth differed by at most 0.011 (means over replicates; at most 0.015 in single replicates).

#### Pedigree component

At the mixing–drift equilibrium of the monogamous model, a random pair of individuals is related through, in expectation, 2 · 4^*d*^*/N*_*e*_ lines of descent of class *d* (*d* = 0: full siblings; *d* = 1: first cousins; …), each with relationship coefficient (twice the kinship) *a*_*d*_ = 4^*−d*^*/*2 and wealth correlation *λ*^2*d*+1^. The count follows because two random members of a generation are full siblings with probability (2+*V*_*n*_)*/*(2*N*) = 2*/N*_*e*_ [31, Eq. 27, without half-sibs], and two individuals have 2^*d*^×2^*d*^ = 4^*d*^ pairs of ancestors *d* generations back, each of which is a full-sibling pair with this probability. The relationship halves with each further generation of descent on either side, whereas the wealth correlation is *λ* for full siblings, who share the midparent wealth, and is multiplied by *λ* for each further generation of descent on either side. Summing over classes then gives geometric series: 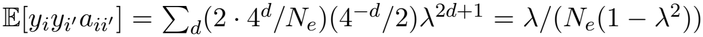, the relatives term of Eq. (2), and 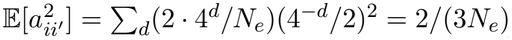.

With *L* unlinked markers the off-diagonal entries of the GRM *G* = *ZZ*^*⊤*^*/L* (*Z*: standardized genotypes) have 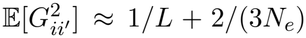 (the 1*/L* term is the variance of off-diagonal GRM entries between unrelated individuals [109]), so the Haseman–Elston estimate 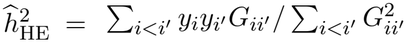 for standardized wealth *y* has expectation

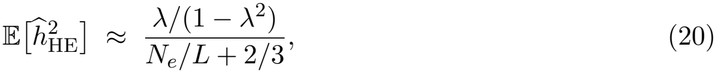

independent of the sample size *n*, and the mean single-marker *χ*^2^ is 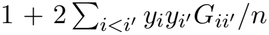 [110, 111], whose expectation reproduces Eq. (8).

Under strong assortment deep relationships cluster by wealth, which raises 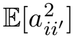 slightly (in the simulations of Table 1, the mean squared off-diagonal GRM entry at *ρ* = 0.95, *N* = 10^4^ and *L* = 50,000 was 8–11% above 1*/L* + 2*/*(3*N*)).

#### Corrections at the mixing–drift equilibrium

Because genotypes affect neither wealth, mating nor fertility, given the realized pedigree and the sample’s wealths the standardized genotype vectors of unlinked markers are independent of wealth and of each other, with a common covariance matrix Θ (the expected relationship matrix of the sample). Each single-marker statistic is then approximately 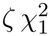 with the same *ζ* = *y*^*⊤*^Θ*y/n* at every marker, whose expectation is Eq. (8). Normality requires many independent lineages. Dividing by a common factor, as genomic control [43] or the LD-score intercept [45, Eq. 1] does, therefore removes this inflation (cf. [44, Sec. 3.2]).

For an LMM with covariance *h*^2^*G* + (1 − *h*^2^)*I* fitted by maximum likelihood with the tested markers in the GRM *G*, the score equation for *h*^2^ makes the mean statistic over those markers one, whatever the cause of inflation [104, Eq. 2], but it does so by lowering every marker’s statistic, causal ones included [101, 104]. If the tested marker is excluded from a GRM of *L*_*G*_ *> n* markers, *h*^2^ = 1, and wealth and the tested marker are treated as independent of the GRM’s eigenvectors, the Marchenko–Pastur law gives a mean statistic of 1*/*(1 − *n/L*_*G*_), which is the factor 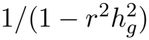 in Eq. 3 of [104] with 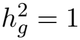 and *r*^2^ ≈ *n/L*_*G*_.

Under the relatives model above, with jointly Gaussian wealths of relatives, Mehler’s formula expands the bivariate normal density of the standardized wealths *y*_*i*_ and 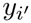 of two relatives with correlation *ϱ*, divided by the product of its marginals, as ∑_*µ*_ *ϱ*^*µ*^He_*µ*_(*y*_*i*_)He 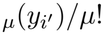. Weighting each term by the class-*d* relationship (2 · 4^*d*^*/N*_*e*_ lines, coefficient 4^−*d*^*/*2, correlation *λ*^2*d*+1^) and summing over classes shows that the expected relationship matrix Θ of the sample, given wealths, has eigenvalues ≈ (*n/N*_*e*_)*λ*^*µ*^*/*(1 − *λ*^2*µ*^) with eigenvectors He_*µ*_(*y*), *µ* = 1, 2, …. Centering removes *µ* = 0. The first eigenvector is wealth itself, and its eigenvalue is the excess mean *χ*^2^ of Eq. (8).

PCs can remove the inflation only if PCA finds this direction, which requires the excess mean *χ*^2^ to exceed roughly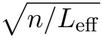, the spiked-eigenvalue threshold used above for the founder axis (with *L*_eff_ the effective number of independent markers, about 6 × 10^4^ in humans [104]).

Individual-based simulations reproduce Eq. (8) and Eq. (20), the latter within 11% for *n* = 500–10^4^ and *L* = 5,000–50,000 (Tables 1 and 2). These simulations used *N* = 10^4^ (and 5 × 10^4^ in Table 1), *V*_*n*_ = 2, *s* = 0 and rank matching, started without founder differentiation and ran for 100, 150 and 250 generations at *ρ* = 0.5, 0.8 and 0.95, with 20,000 tested markers, up to 50,000 further markers for GRMs and PCs, and three replicates.

Sampling the whole population, the mean *χ*^2^ was 2.7, 5.7 and 20.4 at *ρ* = 0.5, 0.8 and 0.95, with 18, 460 and 4,527 of 20,000 markers significant at 5 × 10^−8^. Correction with 10 PCs from all markers left 2.7, 2.2 and 1.8 (15, 6 and 0.3 such markers). An LMM excluding the tested markers (*L*_*G*_ = 50,000) left 1.23 and 1.24 at *ρ* = 0.8 and 0.95, and an LMM including them left 1.00. After genomic control no method left more markers than expected by chance. In samples of a tenth of the population at *ρ* = 0.95, on average 29 markers reached significance at 5 × 10^−8^ without correction (at most 44 in a single replicate; both sets of runs, with 10,000 and 50,000 further markers), and none after any correction. Wealth-shuffled controls were calibrated for every method.

In simulations of repeated colonization, 10 PCs reduced the mean *χ*^2^ of a whole-population sample from 25.5 to 1.9, between the values left by 10 PCs at the mixing–drift equilibrium at *ρ* = 0.8 and 0.95 (2.2 and 1.8), with 1–2 markers per replicate significant at 5 × 10^−8^. These simulations used *N* = 10^4^, *ρ* = 0.9 and five waves of 10% colonists 30 generations apart, each placed three standard deviations above mean wealth and drawn from a source with *F*_*ST*,0_ = 0.02, sampled 15 generations after the last wave (three replicates).

#### Heritability estimates at the equilibrium

REML estimates depend on *n/L* (at *n* = *N* = 10^4^: 0.42–0.66 with *L* = 5,000, where Eq. (20) gives 0.64–7.41, and 0.93–1.00 with *L* = 50,000; Table 1). With 10 PCs as fixed effects, the Haseman–Elston estimate fell by 78–96% at *ρ* = 0.95, 5–76% at *ρ* = 0.8 and 4–33% at *ρ* = 0.5, and stayed above zero in every setting (Table 1). Removing one member of each pair with GRM relationship above 0.025 [103] removes, roughly, relatives up to second cousins (*d* ≤ 2 above), and hence the share 1 − *λ*^6^ of the numerator but most of the relatives’ share of the denominator. The estimate falls when marker noise dominates the denominator, to 0.88, 0.67 and 0.09 of its value at *ρ* = 0.95, 0.8 and 0.5 (*n* = *N* = 10^4^, *L* = 5,000). At *ρ* ≥ 0.8 it rises when relatedness dominates the denominator, e.g., from 21 to 53 at *ρ* = 0.95, *L* = 50,000 (Table 1).

In LD score regression the equilibrium adds the same amount to every marker’s expected *χ*^2^, so it enters the intercept [45, Eq. 1], whose authors note that inflation from cryptic relatedness is not correlated with LD score. The LD-score heritability is then not inflated. We did not simulate this, and the conclusion assumes that recent relatedness is not correlated with LD score in real genomes.

For a biobank-sized sample (*n* = 4.5 × 10^5^, off-diagonal GRM variance 2 × 10^−5^ [109]) from a marriage pool with *λ* = 0.70–0.79, Eqs. (8) and (20) give an excess mean *χ*^2^ of 0.02–0.12 and a Haseman–Elston heritability of 0.003–0.013 for *N*_*e*_ = 8 ×10^6^–2.7 × 10^7^ [97], and 0.6–0.95 and 0.07–0.10 for *N*_*e*_ = 10^6^. In both cases the excess mean *χ*^2^ is below the PCA detection threshold 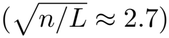. Which *N*_*e*_ applies is unknown.

#### Elite over-reproduction

We ran individual-based simulations (*N* = 10^4^; rank matching at *ρ* = 0.95 with *s* = 0, 0.02, 0.05 and 0.1 and at *ρ* = 0.8 with *s* = 0.1; stochastic rank matching at *ρ* = 0.95 with *s* = 0.05; started from unrelated founders without founder differentiation and run for 4,000 generations, 4 replicates). Table 3 is computed from the pedigree kinship matrix, which is unaffected by the loss of genetic diversity, and Table 4 from markers. The association statistics depend only on wealth and on kinship measured relative to the current population, and fluctuated around stable levels from about generation 1,000 on (Table 3), while heterozygosity kept falling. Classical effective-size formulas [53, 55, 56] come closer for stochastic rank matching (1,378 simulated against 2,000 predicted) than for rank matching (88–1,161 against 588–6,098; Table 3).

Under rank matching at *ρ* = 0.95 and *s >* 0, with the whole population sampled at generation 4,000, the uncorrected mean *χ*^2^ was 82–195, against 20 at *s* = 0 and 34 under stochastic rank matching at *s* = 0.05. The distribution had a lighter tail than a scaled 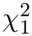: the median-based genomic-control factor was 1.18–1.33 times the mean (Table 4). The 10 largest ancestors 100 generations back, who were 2.9–3.2 standard deviations above the mean wealth of their generation, supplied 4–36% of the genome, and an individual’s share from them correlated 0.92–0.98 with wealth. The leading eigenvector of the pedigree relationship matrix carried 95–99% of the excess and correlated 0.89–0.95 with wealth (Table 3). Correspondingly, 10 PCs left 1.69–1.77 and an LMM excluding the tested markers 1.20–1.27, as at *s* = 0 (1.77 and 1.24). The uncorrected Haseman–Elston estimate was 36–44, against 20 at *s* = 0 and 31 under stochastic rank matching. With 10 PCs it was 0.18–0.40 (Table 4).

If over-reproduction stops, the cross-mate covariance term of the recursion for Cov(*w, g*_*ℓ*_) is *ρ* Cov(*w, g*_*ℓ*_) under rank matching, whatever the shape of E[*g*_*ℓ*_| *w*]. The covariance therefore decays by *λ* per generation, and the excess of *N* E[*R*^2^] over its value at *s* = 0 decays by approximately *λ*^2^ per generation while the wealth variance relaxes to 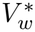 (cf. the corresponding factor in [56]). In simulations in which *s* = 0.05 or 0.1 was set to zero at generation 1,000 (3 replicates per setting, followed for 20 generations), this per-generation factor was 0.951–0.955 at *ρ* = 0.95 (*λ*^2^ = 0.951) and 0.85 at *ρ* = 0.8 (*λ*^2^ = 0.81). Under this approximation, with *λ* = 0.70–0.79 as for the biobank above, 6–15% of the excess remains after four generations and 0.3–2% after eight. PC- and LMM-corrected statistics showed no excess at any time after the switch, whereas the Haseman–Elston estimate rose (39 to 48 by generation 20 at *ρ* = 0.95), possibly because the mean squared relationship, which is the denominator of the estimate, decays faster than the numerator.

Within families, conditional on parental genotypes and wealth, Mendelian segregation is independent of *ε*. Thus, absent discrimination on a trait or ancestry proportion that differs between siblings, the expected within-sibling association is exactly zero.

### I Notation

A prime (^*′*^) denotes an offspring value and a subscript *t* the generation. Subscripts 1 and 2 denote the two mates of a pair (the two parents of an offspring).

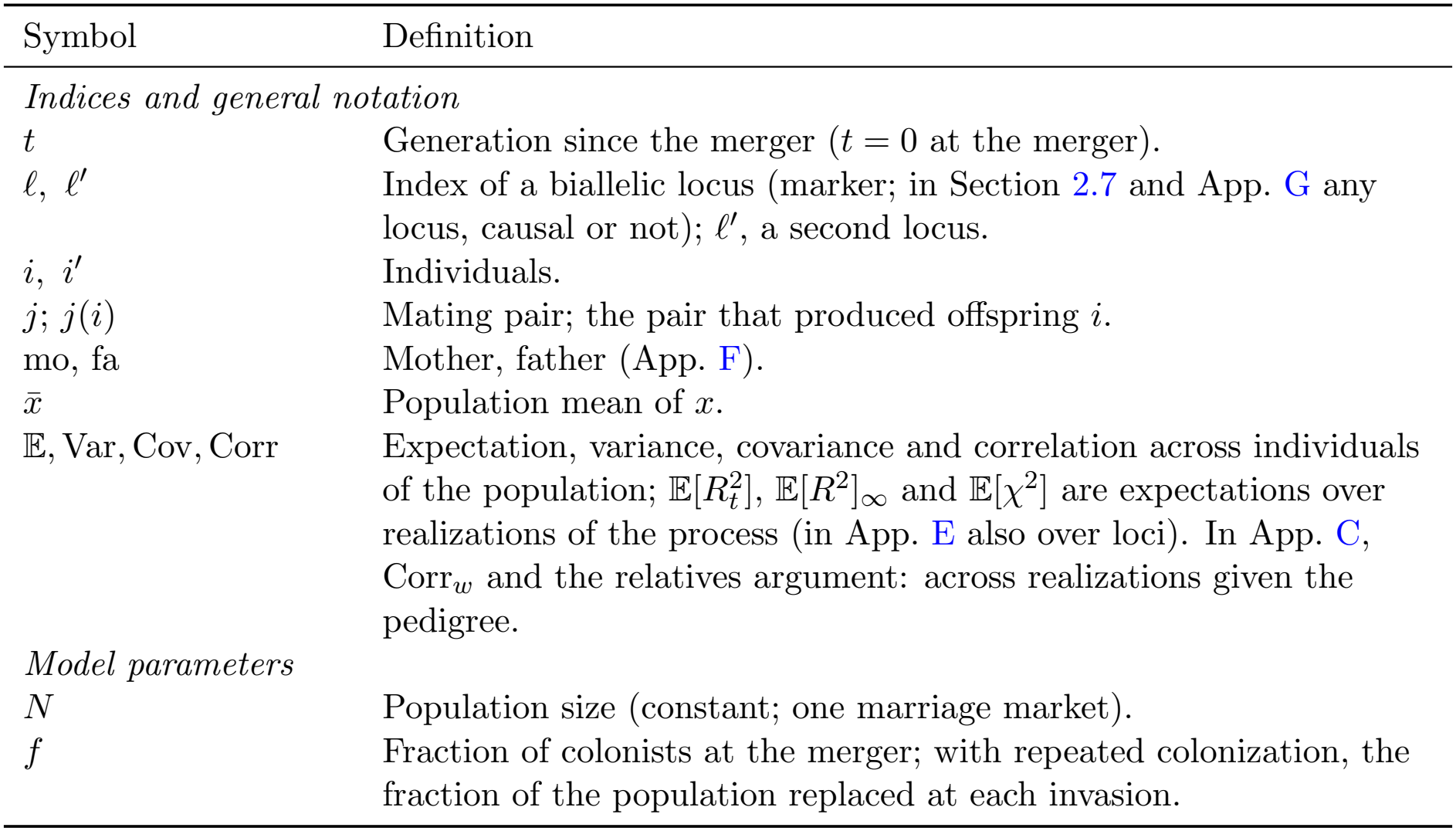
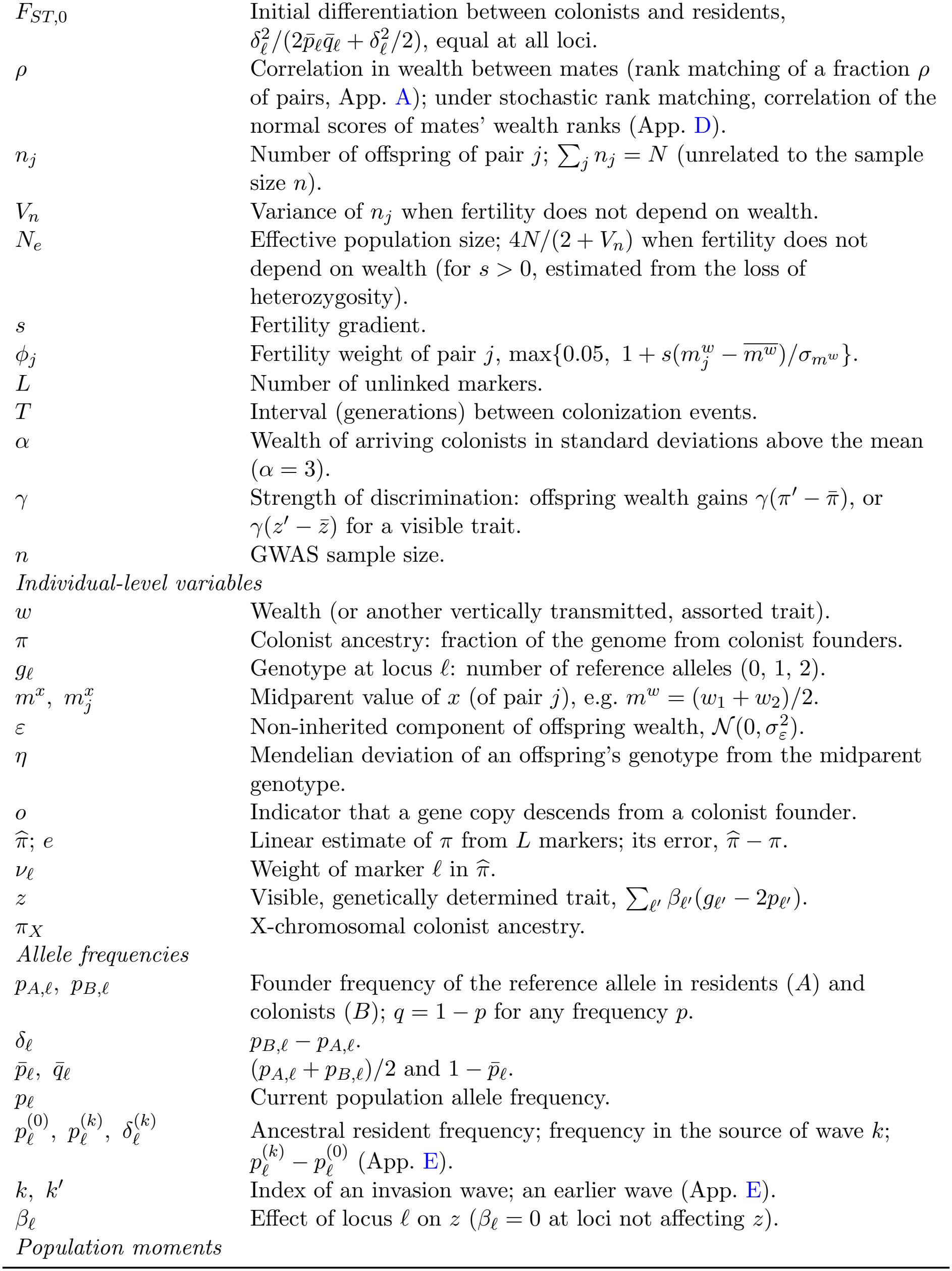
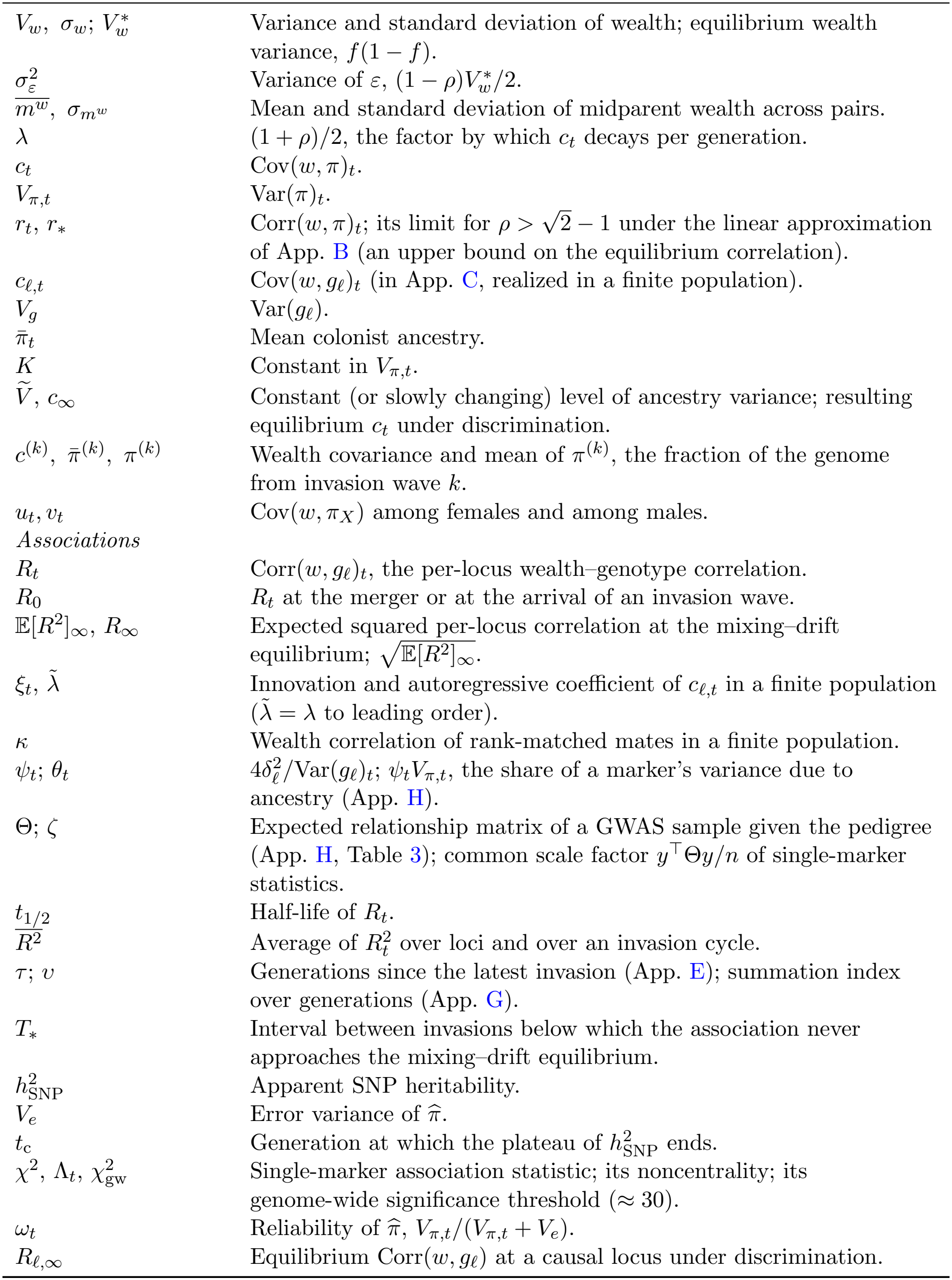
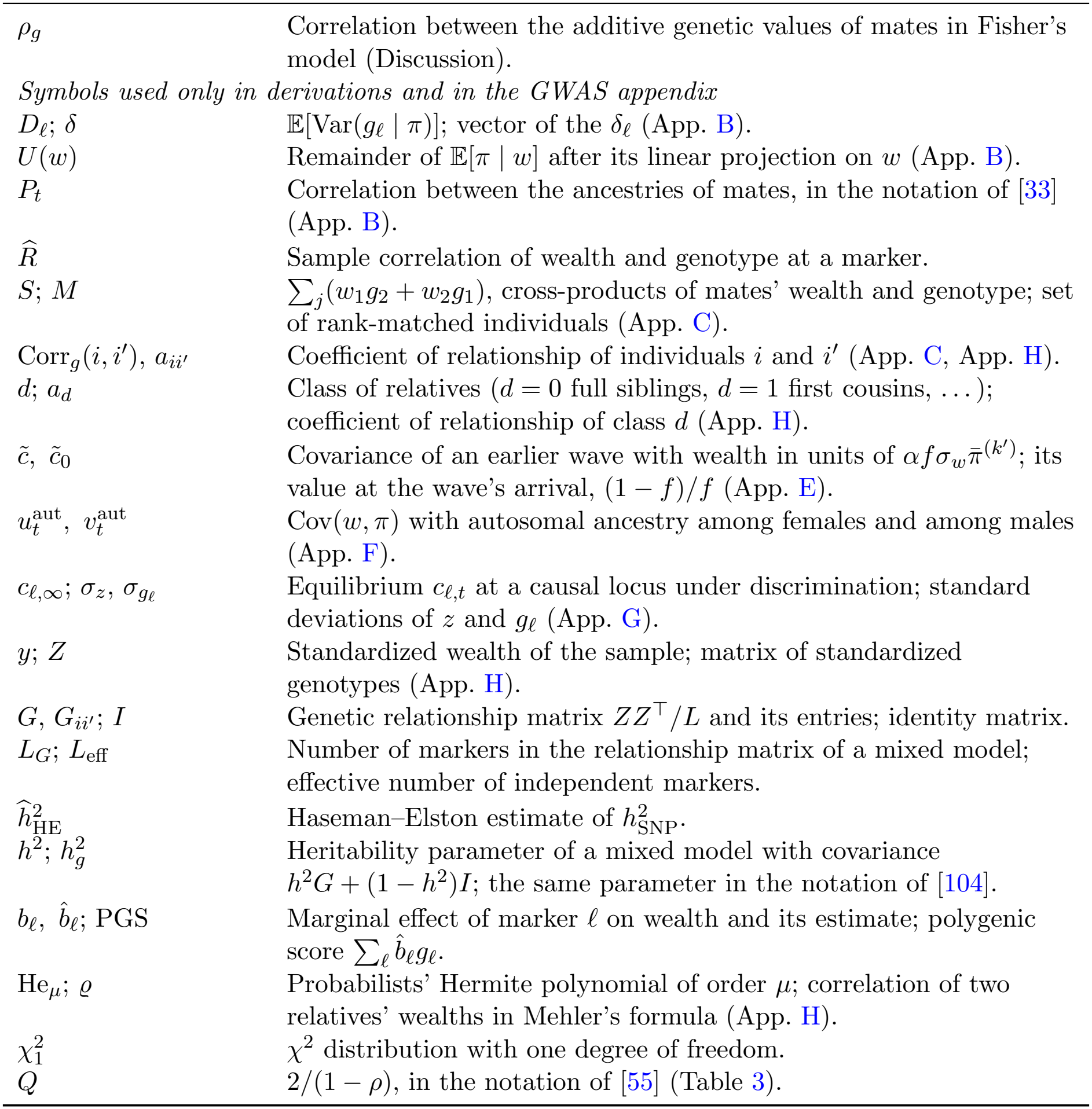

| Symbol | Definition |
|---|---|
| *Indices and general notation* |  |
| *t* | Generation since the merger (*t* = 0 at the merger). |
| *ℓ*, *ℓ*′ | Index of a biallelic locus (marker; in Section 2.7 and App. G any locus, causal or not); *ℓ*′, a second locus. |
| *i*, *i*′ | Individuals. |
| *j*; *j*(*i*) | Mating pair; the pair that produced offspring *i*. |
| mo, fa | Mother, father (App. F). |
| *x̄* | Population mean of *x*. |
| 𝔼, Var, Cov, Corr | Expectation, variance, covariance and correlation across individuals of the population; 𝔼[*R*<sub>*t*</sub><sup>2</sup>], 𝔼[*R*<sup>2</sup>]<sub>∞</sub> and 𝔼[*χ*<sup>2</sup>] are expectations over realizations of the process (in App. E also over loci). In App. C, Corr<sub>*w*</sub> and the relatives argument: across realizations given the pedigree. |
| *Model parameters* |  |
| *N* | Population size (constant; one marriage market). |
| *f* | Fraction of colonists at the merger; with repeated colonization, the fraction of the population replaced at each invasion. |
| *F*<sub>*ST*,0</sub> | Initial differentiation between colonists and residents, *δ*<sub>*ℓ*</sub><sup>2</sup>/(2*p̄*<sub>*ℓ*</sub>*q̄*<sub>*ℓ*</sub> + *δ*<sub>*ℓ*</sub><sup>2</sup>/2), equal at all loci. |
| *ρ* | Correlation in wealth between mates (rank matching of a fraction *ρ* of pairs, App. A); under stochastic rank matching, correlation of the normal scores of mates’ wealth ranks (App. D). |
| *n*<sub>*j*</sub> | Number of offspring of pair *j*; ∑<sub>*j*</sub> *n*<sub>*j*</sub> = *N* (unrelated to the sample size *n*). |
| *V*<sub>*n*</sub> | Variance of *n*<sub>*j*</sub> when fertility does not depend on wealth. |
| *N*<sub>*e*</sub> | Effective population size; 4*N*/(2 + *V*<sub>*n*</sub>) when fertility does not depend on wealth (for *s* > 0, estimated from the loss of heterozygosity). |
| *s* | Fertility gradient. |
| *ϕ*<sub>*j*</sub> | Fertility weight of pair *j*, max{0.05, 1 + *s*(*m*<sub>*j*</sub><sup>*w*</sup> − $\overline{m^w}$)/*σ*<sub>*m*<sup>*w*</sup></sub>}. |
| *L* | Number of unlinked markers. |
| *T* | Interval (generations) between colonization events. |
| *α* | Wealth of arriving colonists in standard deviations above the mean (*α* = 3). |
| *γ* | Strength of discrimination: offspring wealth gains *γ*(*π*′ − *π̄*), or *γ*(*z*′ − *z̄*) for a visible trait. |
| *n* | GWAS sample size. |
| *Individual-level variables* |  |
| *w* | Wealth (or another vertically transmitted, assorted trait). |
| *π* | Colonist ancestry: fraction of the genome from colonist founders. |
| *g*<sub>*ℓ*</sub> | Genotype at locus *ℓ*: number of reference alleles (0, 1, 2). |
| *m*<sup>*x*</sup>, *m*<sub>*j*</sub><sup>*x*</sup> | Midparent value of *x* (of pair *j*), e.g. *m*<sup>*w*</sup> = (*w*<sub>1</sub> + *w*<sub>2</sub>)/2. |
| *ε* | Non-inherited component of offspring wealth, 𝒩(0, *σ*<sub>*ε*</sub><sup>2</sup>). |
| *η* | Mendelian deviation of an offspring’s genotype from the midparent genotype. |
| *o* | Indicator that a gene copy descends from a colonist founder. |
| *π̂*; *e* | Linear estimate of *π* from *L* markers; its error, *π̂* − *π*. |
| *ν*<sub>*ℓ*</sub> | Weight of marker *ℓ* in *π̂*. |
| *z* | Visible, genetically determined trait, ∑<sub>*ℓ*′</sub> *β*<sub>*ℓ*′</sub>(*g*<sub>*ℓ*′</sub> − 2*p*<sub>*ℓ*′</sub>). |
| *π*<sub>*X*</sub> | X-chromosomal colonist ancestry. |
| *Allele frequencies* |  |
| *p*<sub>*A*,*ℓ*</sub>, *p*<sub>*B*,*ℓ*</sub> | Founder frequency of the reference allele in residents (*A*) and colonists (*B*); *q* = 1 − *p* for any frequency *p*. |
| *δ*<sub>*ℓ*</sub> | *p*<sub>*B*,*ℓ*</sub> − *p*<sub>*A*,*ℓ*</sub>. |
| *p̄*<sub>*ℓ*</sub>, *q̄*<sub>*ℓ*</sub> | (*p*<sub>*A*,*ℓ*</sub> + *p*<sub>*B*,*ℓ*</sub>)/2 and 1 − *p̄*<sub>*ℓ*</sub>. |
| *p*<sub>*ℓ*</sub> | Current population allele frequency. |
| *p*<sub>*ℓ*</sub><sup>(0)</sup>, *p*<sub>*ℓ*</sub><sup>(*k*)</sup>, *δ*<sub>*ℓ*</sub><sup>(*k*)</sup> | Ancestral resident frequency; frequency in the source of wave *k*; *p*<sub>*ℓ*</sub><sup>(*k*)</sup> − *p*<sub>*ℓ*</sub><sup>(0)</sup> (App. E). |
| *k*, *k*′ | Index of an invasion wave; an earlier wave (App. E). |
| *β*<sub>*ℓ*</sub> | Effect of locus *ℓ* on *z* (*β*<sub>*ℓ*</sub> = 0 at loci not affecting *z*). |
| *Population moments* |  |
| *V*<sub>*w*</sub>, *σ*<sub>*w*</sub>; *V*<sub>*w*</sub><sup>\*</sup> | Variance and standard deviation of wealth; equilibrium wealth variance, *f*(1 − *f*). |
| *σ*<sub>*ε*</sub><sup>2</sup> | Variance of *ε*, (1 − *ρ*)*V*<sub>*w*</sub><sup>\*</sup>/2. |
| $\overline{m^w}$, *σ*<sub>*m*<sup>*w*</sup></sub> | Mean and standard deviation of midparent wealth across pairs. |
| *λ* | (1 + *ρ*)/2, the factor by which *c*<sub>*t*</sub> decays per generation. |
| *c*<sub>*t*</sub> | Cov(*w*, *π*)<sub>*t*</sub>. |
| *V*<sub>*π*,*t*</sub> | Var(*π*)<sub>*t*</sub>. |
| *r*<sub>*t*</sub>, *r*<sub>\*</sub> | Corr(*w*, *π*)<sub>*t*</sub>; its limit for *ρ* > √2 − 1 under the linear approximation of App. B (an upper bound on the equilibrium correlation). |
| *c*<sub>*ℓ*,*t*</sub> | Cov(*w*, *g*<sub>*ℓ*</sub>)<sub>*t*</sub> (in App. C, realized in a finite population). |
| *V*<sub>*g*</sub> | Var(*g*<sub>*ℓ*</sub>). |
| *π̄*<sub>*t*</sub> | Mean colonist ancestry. |
| *K* | Constant in *V*<sub>*π*,*t*</sub>. |
| *Ṽ*, *c*<sub>∞</sub> | Constant (or slowly changing) level of ancestry variance; resulting equilibrium *c*<sub>*t*</sub> under discrimination. |
| *c*<sup>(*k*)</sup>, *π̄*<sup>(*k*)</sup>, *π*<sup>(*k*)</sup> | Wealth covariance and mean of *π*<sup>(*k*)</sup>, the fraction of the genome from invasion wave *k*. |
| *u*<sub>*t*</sub>, *v*<sub>*t*</sub> | Cov(*w*, *π*<sub>*X*</sub>) among females and among males. |
| *Associations* |  |
| *R*<sub>*t*</sub> | Corr(*w*, *g*<sub>*ℓ*</sub>)<sub>*t*</sub>, the per-locus wealth–genotype correlation. |
| *R*<sub>0</sub> | *R*<sub>*t*</sub> at the merger or at the arrival of an invasion wave. |
| 𝔼[*R*<sup>2</sup>]<sub>∞</sub>, *R*<sub>∞</sub> | Expected squared per-locus correlation at the mixing–drift equilibrium; $\sqrt{\mathbb{E}[R^2]_\infty}$. |
| *ξ*<sub>*t*</sub>, *λ̃* | Innovation and autoregressive coefficient of *c*<sub>*ℓ*,*t*</sub> in a finite population (*λ̃* = *λ* to leading order). |
| *κ* | Wealth correlation of rank-matched mates in a finite population. |
| *ψ*<sub>*t*</sub>; *θ*<sub>*t*</sub> | 4*δ*<sub>*ℓ*</sub><sup>2</sup>/Var(*g*<sub>*ℓ*</sub>)<sub>*t*</sub>; *ψ*<sub>*t*</sub>*V*<sub>*π*,*t*</sub>, the share of a marker’s variance due to ancestry (App. H). |
| Θ; *ζ* | Expected relationship matrix of a GWAS sample given the pedigree (App. H, Table 3); common scale factor *y*<sup>⊤</sup>Θ*y*/*n* of single-marker statistics. |
| *t*<sub>1/2</sub> | Half-life of *R*<sub>*t*</sub>. |
| $\overline{R^2}$ | Average of *R*<sub>*t*</sub><sup>2</sup> over loci and over an invasion cycle. |
| *τ*; *υ* | Generations since the latest invasion (App. E); summation index over generations (App. G). |
| *T*<sub>\*</sub> | Interval between invasions below which the association never approaches the mixing–drift equilibrium. |
| *h*<sub>SNP</sub><sup>2</sup> | Apparent SNP heritability. |
| *V*<sub>*e*</sub> | Error variance of *π̂*. |
| *t*<sub>c</sub> | Generation at which the plateau of *h*<sub>SNP</sub><sup>2</sup> ends. |
| *χ*<sup>2</sup>, Λ<sub>*t*</sub>, *χ*<sub>gw</sub><sup>2</sup> | Single-marker association statistic; its noncentrality; its genome-wide significance threshold (≈ 30). |
| *ω*<sub>*t*</sub> | Reliability of *π̂*, *V*<sub>*π*,*t*</sub>/(*V*<sub>*π*,*t*</sub> + *V*<sub>*e*</sub>). |
| *R*<sub>*ℓ*,∞</sub> | Equilibrium Corr(*w*, *g*<sub>*ℓ*</sub>) at a causal locus under discrimination. |
| *ρ*<sub>*g*</sub> | Correlation between the additive genetic values of mates in Fisher’s model (Discussion). |
| *Symbols used only in derivations and in the GWAS appendix* |  |
| *D*<sub>*ℓ*</sub>; *δ* | 𝔼[Var(*g*<sub>*ℓ*</sub> \| *π*)]; vector of the *δ*<sub>*ℓ*</sub> (App. B). |
| *U*(*w*) | Remainder of 𝔼[*π* \| *w*] after its linear projection on *w* (App. B). |
| *P*<sub>*t*</sub> | Correlation between the ancestries of mates, in the notation of [33] (App. B). |
| *R̂* | Sample correlation of wealth and genotype at a marker. |
| *S*; *M* | ∑<sub>*j*</sub>(*w*<sub>1</sub>*g*<sub>2</sub> + *w*<sub>2</sub>*g*<sub>1</sub>), cross-products of mates’ wealth and genotype; set of rank-matched individuals (App. C). |
| Corr<sub>*g*</sub>(*i*, *i*′), *a*<sub>*ii*′</sub> | Coefficient of relationship of individuals *i* and *i*′ (App. C, App. H). |
| *d*; *a*<sub>*d*</sub> | Class of relatives (*d* = 0 full siblings, *d* = 1 first cousins, ...); coefficient of relationship of class *d* (App. H). |
| *c̃*, *c̃*<sub>0</sub> | Covariance of an earlier wave with wealth in units of *αfσ*<sub>*w*</sub>*π̄*<sup>(*k*′)</sup>; its value at the wave’s arrival, (1 − *f*)/*f* (App. E). |
| *u*<sub>*t*</sub><sup>aut</sup>, *v*<sub>*t*</sub><sup>aut</sup> | Cov(*w*, *π*) with autosomal ancestry among females and among males (App. F). |
| *c*<sub>*ℓ*,∞</sub>; *σ*<sub>*z*</sub>, *σ*<sub>*g*<sub>*ℓ*</sub></sub> | Equilibrium *c*<sub>*ℓ*,*t*</sub> at a causal locus under discrimination; standard deviations of *z* and *g*<sub>*ℓ*</sub> (App. G). |
| *y*; *Z* | Standardized wealth of the sample; matrix of standardized genotypes (App. H). |
| *G*, *G*<sub>*ii*′</sub>; *I* | Genetic relationship matrix *ZZ*<sup>⊤</sup>/*L* and its entries; identity matrix. |
| *L*<sub>*G*</sub>; *L*<sub>eff</sub> | Number of markers in the relationship matrix of a mixed model; effective number of independent markers. |
| *ĥ*<sub>HE</sub><sup>2</sup> | Haseman–Elston estimate of *h*<sub>SNP</sub><sup>2</sup>. |
| *h*<sup>2</sup>; *h*<sub>*g*</sub><sup>2</sup> | Heritability parameter of a mixed model with covariance *h*<sup>2</sup>*G* + (1 − *h*<sup>2</sup>)*I*; the same parameter in the notation of [104]. |
| *b*<sub>*ℓ*</sub>, *b̂*<sub>*ℓ*</sub>; PGS | Marginal effect of marker *ℓ* on wealth and its estimate; polygenic score ∑<sub>*ℓ*</sub> *b̂*<sub>*ℓ*</sub>*g*<sub>*ℓ*</sub>. |
| He<sub>*μ*</sub>; *ϱ* | Probabilists’ Hermite polynomial of order *μ*; correlation of two relatives’ wealths in Mehler’s formula (App. H). |
| *χ*<sub>1</sub><sup>2</sup> | *χ*<sup>2</sup> distribution with one degree of freedom. |
| *Q* | 2/(1 − *ρ*), in the notation of [55] (Table 3). |

